# Timing of arousal-coupled spiking across the mouse brain follows the balance of two opposing neuronal populations

**DOI:** 10.64898/2026.11.29.770088

**Authors:** Martynas Dervinis, Michael Okun

**Affiliations:** Centre for Systems Neuroscience and Department of Neuroscience, Psychology and Behaviour, University of Leicester, Leicester LE1 7RH, UK; Department of Neurology, Mayo Clinic, 200 First Street SW, Rochester, MN 55905, USA; School of Life Sciences, University of Nottingham, Queen’s Medical Centre, Nottingham NG7 2UH, UK

**Keywords:** arousal, pupil, task-positive network, default mode network, infra-slow activity, brain-wide single-unit recording, Neuropixels

## Abstract

Spontaneous brain activity alternates between task-positive and task-negative (default-mode) networks, and in functional imaging this alternation spreads between regions in a consistent order. Neurons whose firing rises or falls with arousal coexist within brain areas, but whether the timing of regional activity follows how these two populations are distributed has not been tested across the brain. We related the spiking of about 220,000 units in awake, head-fixed male and female mice to pupil-linked arousal, combining our own recordings with the Allen Institute and International Brain Laboratory Neuropixels datasets. Slow activity (<1 Hz), and infra-slow activity (<0.1 Hz) where recording duration allowed testing, followed a consistent order: hippocampal spiking preceded cortical spiking, which preceded thalamic spiking and then the pupil. Across 19 area groups, the phase lead of an area over the pupil grew as its proportion of units positively correlated with arousal fell. This relation held within the positively and the negatively correlated populations separately, and so did not merely reflect their mixing. Both populations were present in every sampled region; the proportion of positively correlated units declined from the thalamus through the neocortex to the hippocampus, and the net change in an area’s firing with arousal tracked this proportion. Task-positive and task-negative modes may therefore correspond not to separate networks but to two neuronal populations present throughout the brain in different proportions, with the timing of regional activity following their composition. We discuss whether this timing reflects propagation from transmodal regions or a gradient of multi-timescale adaptation.

**Significance Statement:** In functional imaging, slow activity alternates between the task-positive and the default-mode networks and spreads between regions in a consistent order, but what sets that order is unclear. Relating the spiking of about 220,000 units across the mouse brain to pupil-linked arousal, we find that timing follows cellular composition: regions richer in neurons whose firing falls rather than rises with arousal are active earlier, so that hippocampal spiking precedes neocortical and then thalamic spiking. This relation holds within each of the two neuronal populations, and both are present in every region sampled. The two networks may therefore reflect two intermingled populations rather than separate sets of regions, which bears on where slow brain-state transitions originate.

## Introduction

Early human functional magnetic resonance imaging (fMRI) studies of spontaneous brain activity identified two anticorrelated systems: a task-positive network (TPN) engaged during externally oriented cognition, and a task-negative network (TNN), or default mode network (DMN), associated with internally directed processes (Fox et al., 2005; Fransson, 2005; Golland et al., 2008; Menon, 2023). These networks alternate on slow (<1 Hz) and infra-slow (<0.1 Hz) timescales (Baria et al., 2011; Gohel and Biswal, 2015; Lewis et al., 2016; Kajimura et al., 2023).

Recent work has reframed large-scale brain organisation as a continuous unimodal-transmodal gradient extending from sensory and motor cortices to higher-order association regions, with the DMN at the transmodal apex (Margulies et al., 2016) and homologous patterns in rodents (Lu et al., 2012; Sforazzini et al., 2014; Stafford et al., 2014; Coletta et al., 2020). In this view, the classical TPN-TNN dichotomy reflects the extremes of a continuous axis. Intrinsic timescales lengthen systematically from sensory to transmodal regions (Murray et al., 2014; Runyan et al., 2017; Gao et al., 2020; Soltani et al., 2021), a gradient that, we hypothesise, partly reflects the timescales over which neurons in each region adapt (Beiran and Ostojic, 2019; Muscinelli et al., 2019). Because adaptation advances the phase of a neuron’s response to a slowly varying input (Lundstrom et al., 2008; Lundstrom and Richner, 2023), the timing of regional activity should then vary along the same axis.

What governs transitions between TPN- and TNN-dominated activity remains unresolved. Early fMRI studies proposed a switching role for the salience network (Sridharan et al., 2008; Menon and Uddin, 2010; Menon, 2023). Yet resting-state blood-oxygen-level-dependent signals show activity emerging in posterior sensory regions and spreading anteriorly through attention and control networks (Majeed et al., 2011; Mitra et al., 2014; Raut et al., 2021), whereas wide-field calcium imaging in awake mice suggests the reverse pattern for infra-slow activity, with frontal multimodal regions leading posterior unimodal areas (Mitra et al., 2018).

Cellular-level evidence further challenges a purely network-level interpretation. In rodents, slow and infra-slow population dynamics within medial prefrontal cortex involve anticorrelated neuronal subpopulations (Okun et al., 2019). Similar arousal-linked subdivisions occur in primary visual cortex, hippocampal CA1 and the visual thalamus (Dearnley et al., 2023) and, in brain-wide recordings, in every area examined (Stringer et al., 2019). In the Allen Institute Neuropixels recordings, brain-wide cascades of spiking during immobile rest were formed by two intermixed populations whose proportions differed between hippocampus and thalamus (Liu et al., 2021). Most recently, neurons whose activity rises and neurons whose activity falls with whisking, a marker of arousal, were found throughout the mouse brain in proportions that vary between regions, their summed contributions accounting for brain-wide fluctuations in blood volume (Landemard et al., 2026).

Liu et al. (2021) speculated that the propagation of fMRI activity arises from such regional differences, a hypothesis they considered a challenge to test. Here, we test whether the timing of regional spiking across the mouse brain follows the balance of the two populations. We recorded single-unit activity, in many cases simultaneously, across multiple brain regions in mice and measured pupil area as an index of arousal. Pupil dilation and constriction reflect transitions to high- and low-arousal states, respectively (Reimer et al., 2014; McGinley et al., 2015a; McGinley et al., 2015b), and increased arousal, mediated in part by the noradrenergic locus coeruleus (LC), is associated with engagement of the TPN (Aston-Jones and Cohen, 2005; Joshi et al., 2016; Shine et al., 2016; Shine, 2019). We additionally analysed two publicly available Neuropixels datasets together sampling much of the mouse brain (Siegle et al., 2021; International Brain Laboratory et al., 2025). Both populations were intermingled in every region we sampled, in proportions that varied systematically across the brain, suggesting a cellular counterpart of the TPN-TNN division. The timing of activity also varied along the same axis as its composition, with higher-order association regions leading sensory ones, an ordering we interpret in the Discussion.

## Materials and Methods

### Animals

All experimental procedures were carried out in accordance with the UK Animals (Scientific Procedures) Act 1986 (Amendment Regulations 2012), under Home Office personal and project licences.

Data were obtained from 27 C57BL/6J mice (24 male, 3 female; Charles River; RRID:IMSR_JAX:000664), aged 5-20 weeks and weighing 16-32 g at headplate implantation. Mice were group-housed before implantation and singly housed thereafter, under a 12 h light/12 h dark cycle with food and water ad libitum. All procedures were performed during the light phase. At the end of the experiment, animals were killed by an overdose of sodium pentobarbital (250 mg/kg i.p.), in non-recovery procedures while still under isoflurane anaesthesia. A subset instead received a lower dose (100 mg/kg i.p.) and was perfused transcardially for histology (see Localisation of recording sites).

### Experimental overview

All mice were implanted with a headplate and then underwent one or two craniectomy surgeries followed by chronic probe implantation or acute recording. Recordings were made with chronically implanted Neuronexus probes (10 animals, 62 recordings; implanted for up to 8 weeks), acutely inserted Neuronexus probes (1 animal, 3 recordings) or acutely inserted Neuropixels 1.0 probes (IMEC; 16 animals, 34 recordings; Table 1 and Figure 1A-B). Probes targeted the primary somatosensory cortex (S1), retrosplenial cortex (RSC), hippocampus and the ventrobasal complex of the thalamus (Th). Data from two simultaneously recorded probes were obtained in 62 recordings, 38 of them during wakefulness. Spontaneous activity was recorded in awake, head-fixed animals (63 recordings) or under isoflurane anaesthesia (36 recordings). Recordings lasted 0.17-3.37 h (median 2.00 h; 182.27 h in total). Awake recordings spanned the full range (median 1.87 h) and recordings under anaesthesia 1.42-3.16 h (median 2.00 h). The pupil was imaged in 89 of the 99 recordings (62 of the 63 awake recordings). The 77 units of two awake recordings could not be related to pupil area, because the pupil was not imaged in one and the video was too poor for tracking in the other. Unless stated otherwise, analyses used the awake recordings. The anaesthesia recordings served only to compute phase-frequency profiles with respect to population firing rate (supplemental material). The thalamic data of nine recordings and the ventrobasal data of three recordings in which the probe had missed its target were excluded.

**Figure 1.**
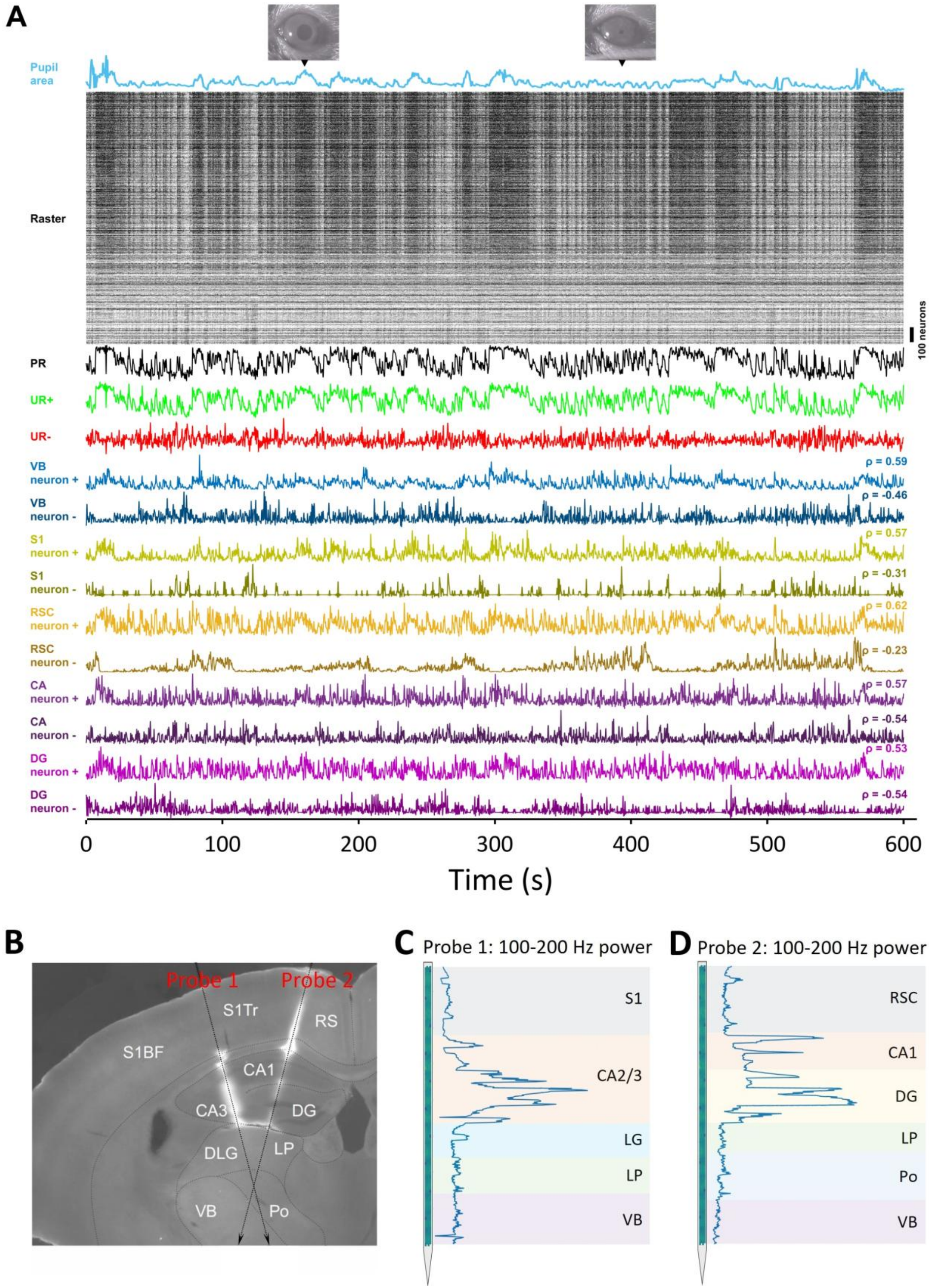
Recording setup. (A) Pupil area (top; images show the eye at two time points) tracks arousal: a dilated pupil corresponds to high arousal. Below, raster of all single- and multi-unit activity recorded with two probes across cortical, hippocampal, and thalamic areas of the mouse brain. Coloured traces show smoothed (low-pass filtered) and normalised firing rates: the rate of the whole population (PR), the summed rates of positively (UR+, green) and negatively (UR−, red) correlated units, and example units positively (+) or negatively (−) correlated with pupil area. ρ, Spearman correlation with pupil area over the whole recording. (B) Coronal section from a different animal showing the fluorescent (DiI) tracks of two probes; for the recording in (A), (C) and (D), recording sites were assigned from the power profile and probe depth (see Methods). (C) Total power in the 100-200 Hz band on the 384 channels of Probe 1. Sharp increases in this band mark the borders of the hippocampus, which generates sharp-wave ripples at these frequencies. (D) As (C), for Probe 2. Abbreviations on the panels: S1, primary somatosensory cortex (S1Tr, trunk region; S1BF, barrel field); RS and RSC, retrosplenial cortex; CA1-CA3, fields of the cornu ammonis; DG, dentate gyrus; DLG and LG, (dorsal) lateral geniculate nucleus; LP, lateral posterior nucleus; VB, ventrobasal complex; Po, posterior complex.

**Table 1.** Implantation setup per animal and unit yield.

| **Implantation setup** | **Type** | **Animals** | **Awake recordings** | **Anaest. recordings** | **Awake SUA** | **Anaest. SUA** |
|---|---|---|---|---|---|---|
| 16-S1† | Chronic | 1 | 5 | 1 | 20 | 2 |
| 32-Th | Chronic | 1 | 4 | 3 | 110 | 15 |
| 16-S1,32-RSC* | Chronic | 8 | 34 | 15 | 456 | 118 |
| 16-S1,32-RSC* | Acute | 1 | 2 | 1 | 17 | 2 |
| 384-S1 | Acute | 1 | 0 | 1 | 0 | 312 |
| 384-RSC | Acute | 3 | 0 | 3 | 0 | 349 |
| 384-S1,384-RSC* | Acute | 12 | 18 | 12 | 4627 | 4015 |
| Total: | - | 27 | 63 | 36 | 5230 | 4813 |

\*Indicates setups where two probes were implanted but did not always yield simultaneous recordings.
†A second probe was implanted but did not function (see Craniectomies).
Abbreviations: A 16-channel Neuronexus probe in the primary somatosensory cortex (16-S1; A1x16-Poly2-5mm-50s-177-CM16LP and A1x16-5mm-25-177-CM16 models were used), a 32-channel Neuronexus probe in the ventrobasal complex of thalamus (32-Th; A1x32-Poly3-5mm-25s-177-CM32), a 32-channel Neuronexus probe in the retrosplenial cortex (32-RSC; A1x32-6mm-100-177-CM32 and A1x32-Edge-5mm-100-177-CM32 models were used), a 384-channel Neuropixels 1.0 probe in the primary somatosensory cortex (384-S1), and a 384-channel Neuropixels 1.0 probe in the retrosplenial cortex (384-RSC), single unit activity (SUA).

### General surgical and recording procedures

Anaesthesia was induced with isoflurane and maintained at 2% during surgery or, to avoid excessive dampening of neural activity, at ∼1% during recordings. Anaesthetic depth was confirmed by the absence of the pedal withdrawal reflex and by the breathing rate, and body temperature was kept at ∼37 °C with a heated pad under closed-loop control (TMP-5, Supertech Instruments). The eyes were protected with Viscotears liquid gel or, during pupil imaging, with periodic saline drops. After recovery procedures, animals were kept in an individual cage on a heated shelf with water and water-soaked food pellets and monitored for signs of pain and distress for at least 1 h, until fully recovered.

### Headplate implantation surgery

After induction of anaesthesia, the head was shaved and depilated (hair removal cream, ∼30 s), and analgesia was given as buprenorphine (0.1 mg/kg, s.c.), local bupivacaine (6-8 mg/kg, s.c.) and carprofen (5 mg/kg, s.c.). In a stereotaxic frame and under aseptic conditions, the skin over the skull was excised and the bone cleaned with saline and hydrogen peroxide, scraped and scored. Bregma and the craniectomy sites were marked, and the headplate was attached horizontally with dental cement (Super-Bond, Sun Medical). Once the cement had cured (∼10 min), the craniectomy sites were covered with Kwik-Cast (WPI) and surgical tape. Oral carprofen (in jelly) was given for a further 3 days.

### Habituation to head fixation

At least 3 days after headplate implantation, animals were habituated to head fixation in a plastic tube in which they could sit or stand comfortably. Head fixation was lengthened from ∼10 min to ∼1 h over three sessions on separate days, with shorter and additional sessions for animals showing unusual signs of distress.

### Craniectomies

Craniectomies were made once animals were habituated to head fixation, except in terminal experiments. Coordinates are in mm relative to bregma, as mediolateral and anteroposterior positions (ML, AP) for craniectomies, with the dorsoventral position from the brain surface (DV) added for probes. Negative values denote the left hemisphere and positions posterior to bregma. After removal of the Kwik-Cast, a small hole or cranial window was drilled over each implantation site.

Two craniectomies were typically made over the left hemisphere, above S1 at (−2.5 to −2.8, −1.8) and above the medial RSC at (−0.5, −1.8), for the 16-S1 and 32-RSC setups of Table 1. All animals implanted with Neuronexus probes received both, except the animal with a thalamic probe (32-Th), which received one at (−1.5, −1.6). Recordings with data from only one probe (16-S1) reflect a malfunction of the second probe. In a subset of Neuropixels sessions only one craniectomy was used because a headstage had malfunctioned (384-S1 and 384-RSC). The dura was kept under saline, and the headplate hollow was sealed with Kwik-Cast secured with tape, also between recordings.

### Chronic Neuronexus probe implantations

Probes, with screw inserts glued to their sides, were lowered one at a time to the saline-covered dura and advanced at a 15° angle at ∼2 μm/s. In most animals two probes were implanted (Table 1, which also gives the probe models). The S1 probe was advanced to (−2.5 to −2.8, −1.8, 0.7-1.0). The RSC probe, whose 32 sites at 100 μm spacing span ∼3.1 mm, was advanced to (−0.5, −1.8, 4.0), sampling cortex, hippocampus, dentate gyrus and thalamus. In one animal a single probe was advanced to (−1.5, −1.6, 3.25) to target the ventrobasal complex of the thalamus (32-Th).

The exposed brain and the probes were covered with Vaseline, and the headplate hollow was filled with silicone gel (Dow Corning 3-4680). Once the gel had set, the probe screws were cemented to the headplate (Simplex Rapid Liquid and Powder). After the cement had hardened (∼10 min), the probes were released from the manipulators, the headstages were detached, and a 3D-printed protective frame was cemented to the headplate.

### Chronic recordings using Neuronexus probes

The animal was head-fixed in a semi-circular plastic tube with its head protruding so that the left pupil could be imaged. Animals were typically recorded several times, no more than five times under recovery anaesthesia. Recordings under anaesthesia always followed an awake recording in the same experiment, after a brief pause for induction and for replacing the tube with the heating pad and temperature probe.

### Acute recordings

For acute Neuronexus recordings, animals were head-fixed as for chronic recordings. The same probe models were advanced to the same coordinates in the awake animal, one at a time, through the intact or resected dura, and left to settle for 10 min before recording. The pupil was imaged throughout. After the first session, the probes were retracted and the animal returned to its cage, or the animal was rapidly anaesthetised and a second session was recorded. Probes were reinserted for each subsequent session. Neuropixels 1.0 probes were inserted in the same way but advanced 4.2 mm through the dura at a 15° angle at ∼2 μm/s. In terminal recordings under anaesthesia, made with both types of probe, headplate implantation and craniectomies were performed in a single session without aseptic conditions or habituation. The ear bars were then released and the head was held by the headplate; the animal was killed after the recording (see Animals).

### Data acquisition

Neuronexus signals were acquired with OpenEphys (https://open-ephys.org/; RRID:SCR_021624) (Siegle et al., 2017) and saved as wideband signals at 30 kHz. Neuropixels signals were acquired with SpikeGLX (http://billkarsh.github.io/SpikeGLX/) as two bands. The action potential band (band-pass filtered at 0.3-10 kHz, sampled at 30 kHz) was used for spike sorting, and the local field potential (LFP) band (0.5-1000 Hz, sampled at 2.5 kHz) to determine structural boundaries and inspect recording quality. Neuronexus recordings were referenced to the headplate, and Neuropixels recordings to the headplate or the probe’s own reference electrode. An analogue signal generated by the pupil camera at each frame refresh (∼24 Hz) was recorded on both probe data streams. It gave each video frame a timestamp in the electrophysiological time base and aligned the two streams of dual-probe recordings.

### Spike sorting and unit inclusion

Spikes were sorted with Kilosort 2.5 (RRID:SCR_016422) (Steinmetz et al., 2021) and curated manually in Phy 1 (Rossant et al., 2016). Each cluster was labelled as a single unit, multi-unit activity or noise from its spike autocorrelogram and refractory-period contamination (counts below 20% of the autocorrelogram shoulders served as a guide), its waveform and spatial footprint across neighbouring channels, its compactness in principal component (PC) space and the stability of its spike amplitudes across the recording. Clusters were split or cleaned by separating distinct amplitude or PC-space groups, and merged when all of these features were similar and continuous. Clusters that otherwise resembled single units but exceeded the contamination guide were labelled as multi-unit activity. Single units with at least 300 spikes in the recording were analysed as units; all other sorted spikes, including those of multi-unit clusters, contributed only to population firing rates (see Phase and coherence analysis). This yielded 603 single units from awake Neuronexus and 4,627 from awake Neuropixels recordings, and 137 and 4,676 from the corresponding recordings under anaesthesia (Table 1).

### Localisation of recording sites

In a few recordings, both Neuropixels probes were coated on one side with DiI (Invitrogen; applied with a syringe and needle over 5-10 min) for histological verification of the probe tracts (Figure 1B). After these recordings the animal was deeply anaesthetised with sodium pentobarbital (100 mg/kg, i.p.) and perfused transcardially with saline and then paraformaldehyde (∼5 min each). The brain was stored in 4% paraformaldehyde at 4 °C for 24 h and transferred to 30% sucrose (w/v). Coronal sections of 80 μm were cut on a Leica VT1200S vibratome, mounted in DAPI-containing medium (Vectashield, Vector Laboratories) and imaged on a Leica DM2500 microscope.

Recording sites were assigned to brain structures from the LFP power profile across channels (Figure 1C, D). For probes that crossed the hippocampus, we plotted the total LFP power in the 100-200 Hz band, which is dominated by hippocampal sharp-wave ripples (Buzsáki, 2006). A sustained elevation of this power, identified visually, marked the channels within the hippocampal formation (the cornu ammonis, CA, and the dentate gyrus, DG), and a dip within it the transition from CA1 to the DG. Channels above the elevation were assigned to the cortex and channels below it to the thalamus, where approximate boundaries were estimated from the known coordinates of the thalamic nuclei (Paxinos and Franklin, 2001).

### Pupil imaging and arousal state classification

The left pupil was imaged (Figure 1A) with a USB camera (Full HD Webcam, ELP, China) fitted, on spacer rings, with a 50 mm focal length M12 mount lens (ACM12B5025IRM12MM, AICO Electronics Limited, China). The camera was placed ∼15 cm from the head (field of view ∼8×8 mm), and recordings were made under low and constant ambient illumination. A custom-built MATLAB (RRID:SCR_001622) script saved the video at ∼24 frames/s.

Pupil videos (165 in total, because acquisition could stop and restart within a session) were processed with DeepLabCut (RRID:SCR_021391) (Mathis et al., 2018). For batch processing, 30 frames from each video were labelled with four points spaced 90° apart around the pupil edge. These opposing markers defined the two axes of an ellipse whose area was taken as the pupil area. The network was trained on 95% of the labelled frames, tested on the remaining 5% and used to label the remaining frames of most videos. Where it did not mark the pupil edge satisfactorily, 100 frames of the individual video were labelled to train a network for that video alone. Videos for which this also failed were excluded from all analyses requiring pupil area. The pupil area signal was low-pass filtered at 2 Hz with a Butterworth filter (Figure 1A).

To contrast high and low arousal, the pupil area signal was divided into octiles, with percentiles computed separately for each recording session (in the Allen dataset, over its locomotion-free periods only). Time points in the lowest octile (≤ 12.5th percentile) defined the low arousal or constricted state, and those in the highest octile (> 87.5th percentile) the high arousal or dilated state.

### External publicly available datasets

In addition to our own data (University of Leicester (UoL) dataset), we analysed the Allen Institute Visual Coding – Neuropixels dataset (Siegle et al., 2021), hereafter the Allen dataset. We used the 26 sessions (one mouse each) recorded with its Functional Connectivity stimulus set, which includes a 30-minute period of spontaneous activity without visual stimulation. Of these, 23 had usable pupil imaging data. Pupil area was taken from the ellipse fitted to the supplied pupil tracking data, resampled to the electrophysiological timebase and low-pass filtered as for our own recordings. Analyses were limited to thalamic, cortical and hippocampal areas (Figure S1A).

We also analysed the Brain Wide Map dataset of the International Brain Laboratory (IBL) (International Brain Laboratory et al., 2025), hereafter the IBL dataset, which comprises 699 probe insertions in 139 animals (an insertion is one probe in one session). We analysed the period of spontaneous activity that followed the behavioural task, during which mice were head-fixed on a fixed platform and did not locomote (Landemard et al., 2026). This period lasted 10 min in 284 and 5 min in 26 of the analysed sessions. Pupil diameter, from the supplied pose estimates, was converted to a measure proportional to pupil area by squaring the radius and then processed as above. All recorded brain areas were included. Of the 352 sessions with such a period, the 310 with a usable pupil recording (479 probe insertions from 102 mice, 71 male and 31 female; Figure S1B) were analysed. In three further sessions the supplied pupil trace was zero throughout.

For both datasets we used the supplied brain area assignments. Whereas units of our own recordings were required to have at least 300 spikes, Allen and IBL units (Kilosort clusters) were selected from the supplied spike times by a refractory-period criterion. The autocorrelogram of each cluster was computed over the whole session in 0.5-ms bins for lags up to 1.5 s and normalised to the level expected from the cluster’s mean firing rate. Its refractory level was the mean of the autocorrelogram at lags of 0–1 ms. Its peak was the maximum, between 2 ms and 1.5 s, of the autocorrelogram smoothed with a moving average (the narrowest of 2.5, 10, 50, 100, 250 and 500 ms for which at least 10 spike pairs were expected per window). The peak was taken to be no lower than the mean-rate level, which was also used when no window met this condition. A cluster was retained as a unit if its refractory level was at most 20% of this peak. Clusters with fewer than 1,000 spikes in the session, whose autocorrelograms are sparse, were also retained if they had at most one interspike interval shorter than 1 ms during the analysed spontaneous periods (in the Allen dataset, those without locomotion). Clusters with fewer than three spikes in the session were not retained. In the IBL dataset, 185,179 of the 216,560 clusters of the analysed sessions were retained (175,840 by the autocorrelogram criterion and 9,339 by the interval criterion). Of the others, 31,185 did not meet the criterion and 196 had fewer than three spikes. The arousal state definition and all analyses below were applied in the same way to the three datasets, except that in the Allen recordings they were restricted to the periods without locomotion (our own and the IBL recordings contained none). One Allen session, in which the mouse ran throughout, had no such period and was not analysed, leaving 22 sessions (16 male and 6 female mice).

### Brain area grouping

Because the three datasets were annotated under different anatomical schemes, recording sites were mapped onto a common set of area labels. In the IBL dataset, each brain region of the IBL’s Beryl mapping (its coarser parcellation of the Allen Common Coordinate Framework, CCF) was assigned to one of 16 broad anatomical groups. Regions of the thalamus, cortex and hippocampus, the amygdalar areas and the claustrum were also assigned a sensory, motor or association functional type, and all other regions were left unclassified. Table S1 lists both assignments for all 268 recorded regions. The olfactory areas of the paleocortex were typed as sensory, and the periallocortex, proisocortex, hippocampus, amygdalar areas and claustrum as association. In the thalamus, the first- and higher-order sensory relay nuclei (including the lateral posterior nucleus, LP, and the posterior complex, PO) were typed as sensory, the ventral anterior-lateral complex (VAL) and the ventral medial nucleus (VM) as motor, and the anterior, mediodorsal, laterodorsal, intralaminar and midline nuclei as association. The reticular nucleus, which does not project to the cortex, and the peripeduncular nucleus were left unclassified, as were the olfactory tubercle (basal ganglia) and, in the hippocampal group, the fasciola cinerea and induseum griseum. The posterior parietal areas VISa and VISrl (anterior and rostrolateral visual areas) were typed as association neocortex. The area labels of the figures denote anatomical groups, functional types, their intersections (for example, sensory-Th for sensory thalamus and assoc-neoCx for association neocortex) or unions of CCF acronyms (for example, VPL-VPM, the ventral posterolateral and ventral posteromedial thalamic nuclei).

Because the same short label covers a different set of regions in each dataset, labels are defined per dataset in Table S2. Area groups with fewer than 10 recordings (the claustrum, with five, and the epithalamus, with nine) were not analysed as separate groups. The units of the claustrum remained in the association areas. The area sets of the two scatter analyses relating firing rate change and phase to positive fraction are listed in Tables S3 and S4.

### Unit classification

Spike trains were binned into 5 s bins (0.2 Hz sampling rate; only whole bins within each analysed period were used). The pupil area signal was brought to the same resolution (sampled at the bin times in our own and the Allen recordings; averaged over 5 s in the IBL dataset). For each unit selected as described above, we calculated the zero-lag Spearman’s rank correlation coefficient (ρ) between its binned spike count and pupil area over all periods without locomotion. Units with ρ ≥ 0 formed the positively correlated (positive) subpopulation and units with ρ < 0 the negatively correlated (negative) subpopulation (Figure 1A). Classification used the sign of ρ alone, without a significance threshold. Units with a correlation of exactly zero were thus counted as positive (501 of the 27,566 Allen units, 133 of the 185,179 IBL units and none of our own). Of these, 485 Allen units fired no spike in the analysed bins, so that their correlation could not be computed and was set to zero. The remaining 16 Allen and 133 IBL units did fire, almost all of them in only a few bins or in sessions with few bins. The positive fraction of an area was computed for each recording that contributed at least two classified units to the area (in our own recordings, on one probe), as the fraction of these units with ρ ≥ 0, and then averaged across recordings.

### Phase and coherence analysis

The phase relationship between the spiking of each unit and a reference signal was estimated with the frequency-dependent multitaper coherence method described previously (Mitra and Bokil, 2007; Okun et al., 2019), at frequencies between 0.01 and 2 Hz. Coherence and phase were estimated in frequency bands a factor of 1.6 wide (2 for the IBL dataset). Each band was estimated from windows four times the period of its upper edge, with three tapers (five for the Allen dataset), giving a half-bandwidth of 0.75 (Allen: 1.25) times that upper edge. A phase quoted at a single frequency therefore refers to a band around it. Phase is in radians, positive values indicating that unit spiking leads the reference signal. In the Allen recordings, coherence was estimated over all locomotion-free periods of a session joined end to end. Because these periods were short, windows at the lowest frequencies often spanned a junction between two periods (on average across units, about 11% of the windows at 0.5 Hz, 38% at 0.1 Hz and more than half at frequencies below about 0.04 Hz). Estimates at these lowest frequencies are therefore unreliable and are shaded where shown.

To relate spiking to arousal, the reference signal was the low-pass filtered pupil area (all three datasets; the only reference used for the IBL dataset). To relate spiking to activity elsewhere in the brain (our own and the Allen recordings), it was the population firing rate of a different brain area recorded in the same session, summed across all single and multi-units assigned to that area. For each reference area we also constructed positive and negative reference signals. In the Allen recordings these summed the spikes of the area’s positive or negative single units. In our recordings they summed the spikes of all of the area’s sorted clusters, single- and multi-unit, each assigned to the positive or negative group by the sign of its own correlation with pupil area (ρ, computed as in Unit classification). Positive units were referenced to the positive and negative units to the negative population rate, so that phase relationships were always evaluated within a subpopulation. The joint population was referenced to the total population rate. Test units and reference rates always came from different brain areas, so no unit contributed to its own reference.

At each frequency, coherence was deemed significant if it exceeded the theoretical 95% confidence level for zero coherence of the multitaper estimate (Mitra and Bokil, 2007). Coherence values were adjusted to a common reference firing rate of 1 spike/s (Aoi et al., 2015), which does not affect this criterion. Units failing it were counted as non-significant in the histograms and excluded from all circular statistics.

### Log firing rate analysis

The firing rate of a unit in an arousal state was its spike count in that state divided by the time spent in it, log₁₀-transformed. A rate of zero was assigned a log₁₀ value of −3, so that every unit contributed to both states. Rates were pooled across units and recordings into distributions with a bin width of 0.35. Because these distributions have long lower tails, the constricted and dilated states (low and high arousal) were compared by their medians and by their spreads (interquartile ranges). The firing rate change of an area was the difference between its dilated and constricted medians. In the IBL dataset, units firing fewer than 50 spikes per hour over the whole recording were excluded from this analysis (19,451 of the 185,179 units).

### Experimental design and statistical analysis

Spontaneous single-unit activity was related to pupil area in three datasets: 61 awake recordings from 16 of the 27 mice recorded in our laboratory (Table 1), 22 sessions (one mouse each) in the Allen dataset and 310 sessions from 102 mice in the IBL dataset. Comparisons were made between brain areas and between the constricted and dilated pupil states. Table S5 lists the numbers of units, per-recording values, recordings and animals behind every area label.

Circular statistics were computed with the CircStat toolbox (RRID:SCR_016651) for MATLAB (Berens, 2009), except that medians of the IBL data were found by a grid search (0.001 rad steps) for the angle with the smallest mean circular distance to the sample. Phase distributions were summarised by their circular mean and median. Error bars on circular means are 95% confidence intervals computed from the mean resultant length, which assume a unimodal sample and are only approximate for bimodal joint populations. Departure from uniformity was assessed with the Rayleigh test. Because a significant result does not exclude multimodality, the number of modes was estimated with a kernel density excess mass procedure (Fisher and Marron, 2001), with the Watson U² statistic as the goodness-of-fit criterion (Watson, 1961).

Phases were smoothed with kernels of decreasing width, and the number of modes reported is the smallest for which the smoothed density fitted the data. Modes holding 5% or less of the probability mass were merged or dropped. This procedure estimates the number of modes and does not test it (see the note to Table 5).

Phase distributions of joint populations can be bimodal and were therefore compared with the nonparametric Mardia-Watson-Wheeler test for equal distributions (Mardia, 1972; Fisher, 1993). Its W statistic was referred to a χ² distribution with 2(k − 1) degrees of freedom for k groups.

Because this test is sensitive to any difference between distributions (location, concentration or the weights of two modes), a significant result shows that two distributions differ, not which area leads. Distributions of the positive and negative subpopulations were treated as unimodal and compared with the parametric Watson-Williams multi-sample test for equal means. Its F statistic has 1 and n − 2 degrees of freedom for two samples. Statements about the order of areas rest on these comparisons. Because the Watson-Williams test assumes approximately von Mises distributions and is unreliable for dispersed data, the Mardia-Watson-Wheeler test was used in its place where the sample-size-weighted mean resultant length r_w_ of the two samples fell below 0.45. These comparisons, and those with r_w_ close to this limit, are indicated where they are reported. P values were corrected with the Holm–Bonferroni procedure (Holm, 1979) across the comparisons shown in the same figure panel. A comparison that is the only one of its panel was not corrected.

Hippocampal and cortical timing were compared through the coherence phases of thalamic units with respect to the hippocampal and to the cortical population rates. Each thalamic unit contributes a phase for every reference population with which its spiking was significantly coherent (CA1, CA3 and DG for the hippocampus, S1 and RSC for the cortex in our recordings, so up to three hippocampal and two cortical phases per unit). The two phase samples therefore overlap without being identical, are not strictly paired, and were compared as independent samples.

Positive fractions were compared between areas with t-tests on the per-recording values and are reported with the 95% confidence interval of their mean (t distribution, sample standard deviation). Independent-samples tests were used in our own recordings and the IBL dataset, where the areas compared came from partly different recordings, and paired tests across sessions in the Allen dataset, where every session contributed all areas. The significance of the correlation of a unit with pupil area was assessed against the correlations obtained after shifting the pupil series circularly by every whole number of 5-s bins between 60 s and the length of the series minus 60 s, which preserves the autocorrelation of both signals. The two-sided p value was (1 + the number of shifts with an absolute correlation at least as large as the observed one) / (1 + the number of shifts). The positive fraction among the significantly correlated units of an area was computed for recordings with at least two such units.

Medians of the log firing rate distributions of the two arousal states were compared with the paired Wilcoxon signed-rank test (normal approximation) and are shown with distribution-free 95% confidence intervals based on binomial order statistics. Spreads were compared with a paired test of scale: the absolute deviations of each unit’s log rate from the median of the state, taken in each state, were compared with the Wilcoxon signed-rank test. The relation between the change in median log firing rate and the positive fraction across area groups (Table S3) was assessed with Spearman’s rank correlation. The line shown is a linear fit.

The relation between the mean phase of an area group and its positive fraction (area groups in Table S4) was also assessed with Spearman’s rank correlation. A rank correlation can be used because the phases do not wrap around the circle: on the interval [0, 2π), the mean phases of the area groups of each population lay within an arc shorter than half the circle. The line shown is a linear-circular regression fit. All tests with a direction were two-sided.

### Software and data availability

Custom analysis code will be made publicly available on GitHub, and the raw and spike-sorted electrophysiological data from our own recordings will be made publicly available in Neurodata Without Borders (NWB; RRID:SCR_015242) (Rübel et al., 2022) format on the DANDI Archive (RRID:SCR_017571).

The Allen dataset is publicly available from the Allen Institute for Brain Science through the AllenSDK, and the IBL dataset from the International Brain Laboratory through its Open Neurophysiology Environment interface (https://openalyx.internationalbrainlab.org). Both datasets are also available in NWB format from the DANDI Archive: the Functional Connectivity stimulus set of the Allen dataset as dandiset 000022 (https://doi.org/10.48324/dandi.000022/0.251116.2247) and the IBL dataset as dandiset 000409 (https://doi.org/10.48324/dandi.000409/0.260309.1324). The IBL files on DANDI hold a later revision of the spike sorting than the one analysed here.

## Results

### Units positively and negatively correlated with arousal are present throughout the brain

We analysed 5,144 single units from 61 of our own awake recordings in 16 mice (2,362 thalamic, 1,656 cortical and 1,126 hippocampal units). The Allen dataset contributed 27,566 single units from 22 recording sessions, and the IBL dataset 185,179 units from 479 probe insertions in 310 recording sessions from 102 mice (Figure S1; Table S5). In our own recordings 5,230 single units were isolated in 63 awake recordings and 4,813 in 36 recordings under anaesthesia, one of which yielded no single units. Data from probes that had missed their target were not analysed, and two awake recordings had no usable pupil data (see Methods).

In every region sampled, spontaneous single-unit activity was correlated with fluctuations in arousal indexed by pupil area, and both positively and negatively correlated units were present. In the example recording of Figure 1A, the summed activity of positively correlated units (green) and that of negatively correlated units (red) fluctuate in opposite directions with pupil area. Individual units of both types were recorded in each major area sampled.

### The positive fraction varies systematically across the brain

In our own recordings the positive fraction was higher in unimodal or sensory areas and lower in transmodal or association areas. It was 0.92±0.032 (95% confidence interval) in the thalamus, 0.66±0.079 in S1, 0.65±0.063 across cortical areas (S1 and RSC values pooled), 0.61±0.106 in RSC, 0.49±0.071 in the fields of CA, 0.38±0.073 across the hippocampus, and 0.30±0.093 in the DG (Table 2, Figure 2A). The thalamic-cortical (independent-samples t-test, t(101)=6.63, p=3.4×10⁻⁹) and cortical-hippocampal (t(93)=5.30, p=7.8×10⁻⁷) differences were significant (p values Holm-corrected).

**Figure 2.**
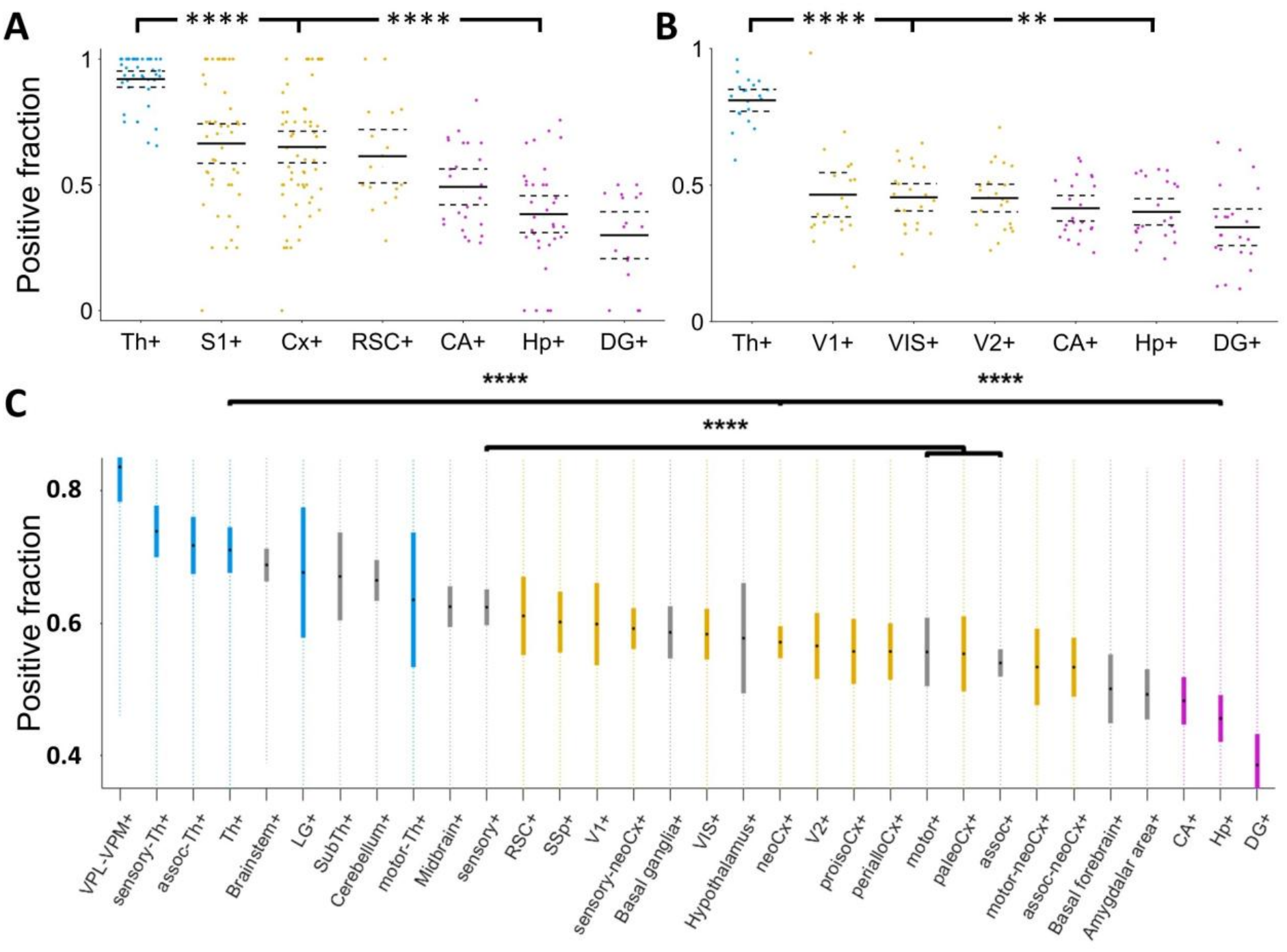
The positive fraction decreases along the information processing hierarchy. (A) Positive fraction (the fraction of units positively correlated with pupil area, marked “+” on the area labels) in thalamic (Th, blue), cortical (Cx, yellow) and hippocampal (Hp, magenta) brain areas in our own recordings, ordered left to right by decreasing positive fraction. Data points are individual recordings (data series with at least two units); the solid and dashed black horizontal lines mark the mean and the bounds of its 95% confidence interval. Asterisks denote the significance of Holm-corrected independent-samples t-tests comparing the bracketed groups (****p<0.0001). (B) Same as (A) but for the Allen dataset (VIS, visual cortex). Asterisks denote the significance of Holm-corrected paired t-tests across sessions (****p<0.0001, **p<0.01). (C) Same as (A) but for the IBL dataset, covering the 32 anatomical/functional area groups with at least 10 recordings. Black dots are the means and coloured vertical bars the 95% confidence intervals; dotted vertical lines show the range (minimum to maximum) of the per-recording fractions, which in most areas extends beyond the plotted range, as do the confidence intervals of VPL-VPM and DG. Thalamus-, cortex- and hippocampus-related areas are coloured as in (A); groups that belong to none of these three, including the functional groups, are grey. Asterisks denote the significance of independent-samples t-tests comparing thalamus vs. neocortex, neocortex vs. hippocampus, and sensory vs. association and motor areas combined, with p values Holm-corrected across these and the association vs. motor comparison (****p<0.0001); the latter was not significant (p = 0.50) and is not marked.

**Table 2.**
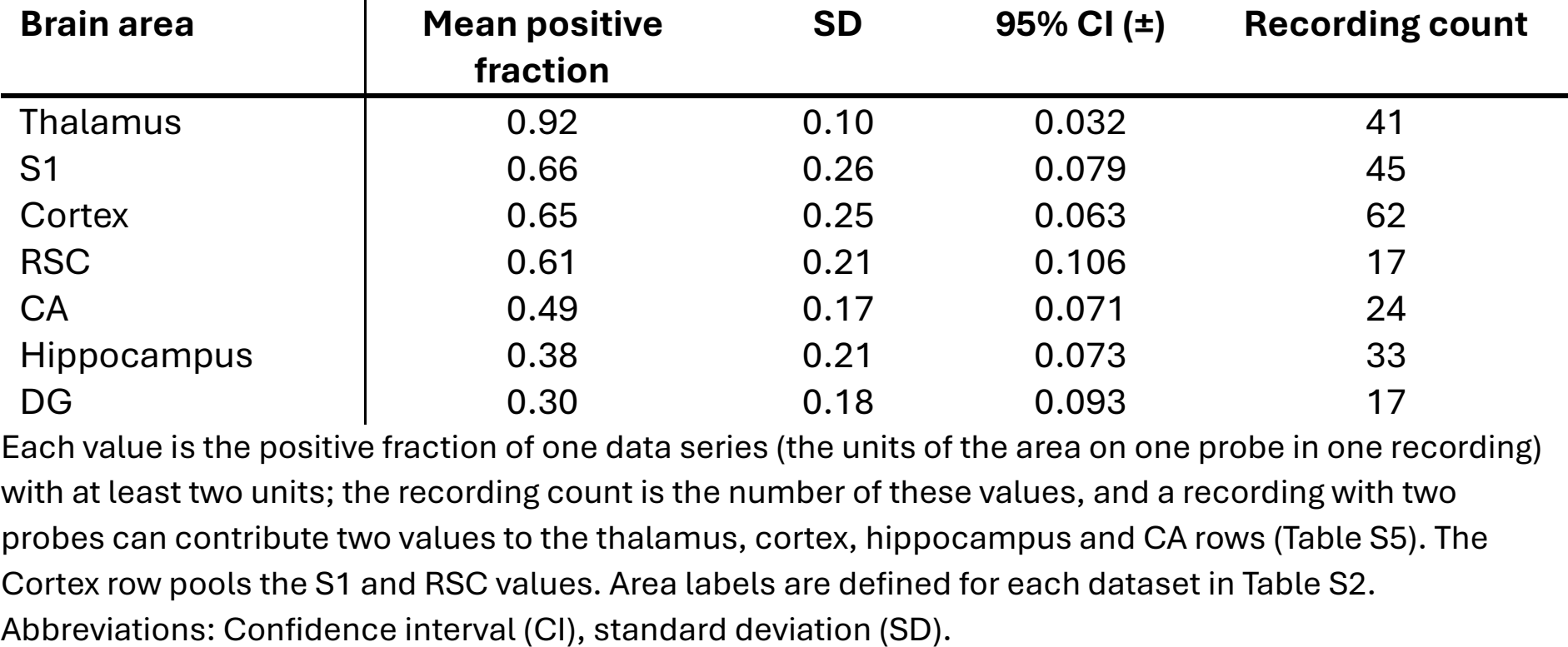
Positive fraction (fraction of units positively correlated with arousal) across brain areas in our own recordings.

| **Brain area** | **Mean positive fraction** | **SD** | **95% CI (±)** | **Recording count** |
|---|---|---|---|---|
| Thalamus | 0.92 | 0.10 | 0.032 | 41 |
| S1 | 0.66 | 0.26 | 0.079 | 45 |
| Cortex | 0.65 | 0.25 | 0.063 | 62 |
| RSC | 0.61 | 0.21 | 0.106 | 17 |
| CA | 0.49 | 0.17 | 0.071 | 24 |
| Hippocampus | 0.38 | 0.21 | 0.073 | 33 |
| DG | 0.30 | 0.18 | 0.093 | 17 |

Each value is the positive fraction of one data series (the units of the area on one probe in one recording) with at least two units; the recording count is the number of these values, and a recording with two probes can contribute two values to the thalamus, cortex, hippocampus and CA rows (Table S5). The Cortex row pools the S1 and RSC values. Area labels are defined for each dataset in Table S2.
Abbreviations: Confidence interval (CI), standard deviation (SD).

A similar gradient emerged in the visual system in the Allen dataset. The positive fraction was 0.81±0.040 in the thalamus, 0.46±0.081 in the primary visual cortex (V1), 0.46±0.050 across the visual cortex, 0.45±0.050 in the secondary visual cortex (V2), 0.42±0.047 in the fields of CA, 0.40±0.048 across the hippocampus, and 0.35±0.067 in the DG (Table 3, Figure 2B). It was higher in the thalamus than in the visual cortex (paired t-test across sessions, t(19)=10.4, p=5.5×10⁻⁹; 19 of 20 sessions) and higher in the visual cortex than in the hippocampus (t(21)=3.40, p=0.0027; 17 of 22 sessions; p values Holm-corrected).

**Table 3.** Positive fraction across brain areas in the Allen dataset.

| **Brain area** | **Mean positive fraction** | **SD** | **95% CI (±)** | **Recording count** |
|---|---|---|---|---|
| Thalamus | 0.81 | 0.09 | 0.040 | 20 |
| V1 | 0.46 | 0.17 | 0.081 | 20 |
| Visual cortex | 0.46 | 0.11 | 0.050 | 22 |
| V2 | 0.45 | 0.11 | 0.050 | 22 |
| CA | 0.42 | 0.11 | 0.047 | 22 |
| Hippocampus | 0.40 | 0.11 | 0.048 | 22 |
| DG | 0.35 | 0.15 | 0.067 | 22 |

A recording is one session; an area enters for a session that has at least two units of it (Table S5). Area labels are defined for each dataset in Table S2. Abbreviations: Confidence interval (CI), standard deviation (SD).

The unimodal-transmodal gradient was replicated in the larger IBL dataset, which covers most of the brain and in which the two populations have been mapped using whisking as an alternative index of arousal (Landemard et al., 2026). The positive fraction was larger in the thalamus than in the neocortex (0.710±0.035 vs. 0.571±0.024, t(295)=6.67, p=5.1×10⁻¹⁰), and larger in the neocortex than in the hippocampus (0.571±0.024 vs. 0.456±0.035, t(299)=5.47, p=2.9×10⁻⁷; Table 4, Figure 2C). The breadth of this dataset also allowed all recorded areas to be grouped by functional type. Sensory areas had a larger positive fraction than motor and association areas combined (0.624±0.027 vs. 0.540±0.020, t(425)=5.00, p=1.7×10⁻⁶; Figure 2C). Motor and association areas did not differ significantly (0.556±0.052 vs. 0.540±0.021, t(284)=0.67, p=0.50; p values Holm-corrected across these four comparisons). Motor areas therefore group with association rather than sensory areas on this measure, consistent with reports that rodent motor areas occupy intermediate rather than strictly unimodal positions on the cortical gradient (Coletta et al., 2020; Huntenburg et al., 2021).

**Table 4.** Positive fraction across brain areas in the IBL dataset.

| **Brain area** | **Mean positive fraction** | **SD** | **95% CI (±)** | **Recording count** |
|---|---|---|---|---|
| VPL-VPM | 0.836 | 0.136 | 0.053 | 28 |
| Sensory thalamus | 0.738 | 0.177 | 0.039 | 81 |
| Association thalamus | 0.717 | 0.188 | 0.043 | 75 |
| Thalamus | 0.710 | 0.186 | 0.035 | 114 |
| Brainstem | 0.688 | 0.123 | 0.025 | 98 |
| LG | 0.676 | 0.227 | 0.098 | 23 |
| Subthalamus | 0.670 | 0.171 | 0.067 | 28 |
| Cerebellum | 0.664 | 0.136 | 0.031 | 77 |
| Motor thalamus | 0.635 | 0.169 | 0.102 | 13 |
| Midbrain | 0.625 | 0.167 | 0.031 | 114 |
| Sensory areas | 0.624 | 0.187 | 0.027 | 186 |
| RSC | 0.611 | 0.172 | 0.059 | 35 |
| SSp | 0.602 | 0.170 | 0.046 | 55 |
| V1 | 0.598 | 0.181 | 0.062 | 35 |
| Sensory neocortex | 0.592 | 0.170 | 0.031 | 120 |
| Basal ganglia | 0.586 | 0.167 | 0.040 | 71 |
| Visual cortex | 0.583 | 0.180 | 0.038 | 87 |
| Hypothalamus | 0.577 | 0.223 | 0.083 | 30 |
| Neocortex | 0.571 | 0.167 | 0.024 | 183 |
| V2 | 0.566 | 0.206 | 0.050 | 68 |
| Proisocortex | 0.557 | 0.169 | 0.049 | 48 |
| Periallocortex | 0.557 | 0.188 | 0.043 | 77 |
| Motor areas | 0.556 | 0.192 | 0.052 | 55 |
| Paleocortex | 0.554 | 0.182 | 0.057 | 42 |
| Association areas | 0.540 | 0.159 | 0.021 | 231 |
| Motor neocortex | 0.534 | 0.190 | 0.058 | 44 |
| Association neocortex | 0.533 | 0.186 | 0.045 | 69 |
| Basal forebrain | 0.501 | 0.171 | 0.052 | 44 |
| Amygdalar areas | 0.492 | 0.141 | 0.038 | 55 |
| CA | 0.483 | 0.184 | 0.036 | 103 |
| Hippocampus | 0.456 | 0.194 | 0.035 | 118 |
| DG | 0.386 | 0.223 | 0.047 | 89 |

A recording is one session (all probes together); an area group enters for a session that has at least two units of it (Table S5). Area groups with fewer than 10 recordings (the claustrum and the epithalamus) are not listed. The hippocampus comprises CA1, CA2, CA3, DG, fasciola cinerea and induseum griseum; all area labels are defined for each dataset in Table S2. Abbreviations: Hippocampal fields of cornu ammonis (CA), confidence interval (CI), dentate gyrus (DG), lateral geniculate nucleus (LG), primary somatosensory cortex (SSp), primary visual cortex (V1), retrosplenial cortex (RSC), secondary visual cortex (V2), standard deviation (SD), ventral posterolateral nucleus (VPL), ventral posteromedial nucleus (VPM).

These results do not rest on units with weak correlations. Each unit’s correlation was tested against the correlations obtained after shifting the pupil trace in time (see Experimental design and statistical analysis). By this test, 62–82% of the units of an area were significantly correlated with pupil area in our own recordings, 49–63% in the Allen dataset and 16–45% in the IBL dataset, against the 5% expected by chance. Every area of every dataset contained both significantly positive and significantly negative units. The positive fraction among the significant units kept the same order. It was 0.98 in the thalamus, 0.69 in the cortex and 0.39 in the hippocampus in our own recordings (t(95)=6.89, p=1.2×10⁻⁹ and t(86)=5.60, p=2.5×10⁻⁷), 0.90, 0.41 and 0.37 in the Allen dataset (paired t(17)=12.8, p=7.3×10⁻¹⁰ and t(18)=2.17, p=0.044), and 0.80, 0.64 and 0.46 in the IBL dataset (t(271)=5.07, p=2.9×10⁻⁶ and t(274)=5.18, p=2.1×10⁻⁶; p values Holm-corrected within each dataset).

### Positive and negative subpopulations form two broad modes rather than disjoint classes

We next asked whether the two subpopulations form disjoint classes or the extremes of a continuum, using coherence analysis to construct phase-frequency profiles relative to pupil area for every unit of our own recordings. Bimodal distributions of spike-pupil phase, with peaks about π apart at infra-slow frequency, have been described in medial prefrontal cortex (Okun et al., 2019), and coupling of spiking to pupil dynamics from seconds to minutes in the visual thalamus (Crombie et al., 2024). Here we compare such distributions between thalamus, RSC and DG recorded with the same methods.

In the profiles of all units of one example animal for each of the thalamus, RSC and DG (Figure 3A, E, I), most units fell into one of two bands of preferred phase. Both bands advanced with frequency, by 0.4 to 1.8 rad between 0.05 and 0.5 Hz, and units largely kept to their band, so that the two bands remained distinct across the infra-slow to slow frequency range. In the RSC they stayed 2.9 rad apart at both 0.05 and 0.5 Hz (Table 5). A substantial proportion of units, however, preferred intermediate phases or did not keep to one band across frequencies. Pooled across all recording sessions, preferred phases nonetheless formed distinct bands (Figure 3B, F, J).

**Figure 3.**
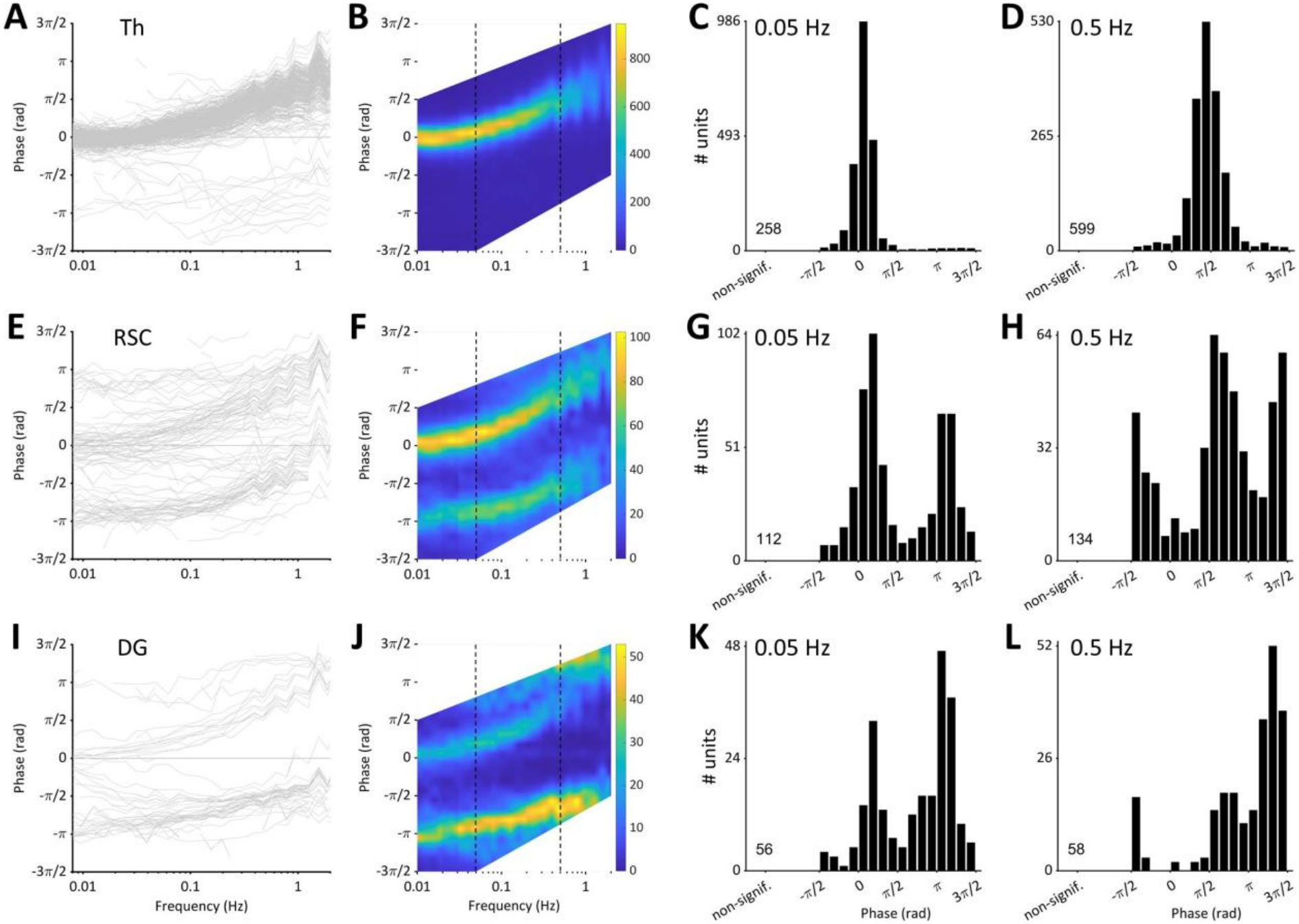
Unit phase distributions relative to pupil area differ between the thalamus, retrosplenial cortex and dentate gyrus. (A) Phases of the activity of all thalamic (Th) units of an example animal (383 units from three recordings) with respect to pupil area across the infra-slow to slow frequency range, estimated using coherence analysis (UoL dataset). Positive phase indicates a lead relative to pupil area. (B) Unit activity phase density colour map of all thalamic units recorded in our study (2,362 units from 44 recordings in 14 animals). Colour shows the number of units per phase bin of π/8 at each frequency, after smoothing. The white corners lie outside the range of phases shown, which shifts upwards with frequency; the vertical dashed lines mark 0.05 and 0.5 Hz. (C) A thalamic unit phase histogram at 0.05 Hz (infra-slow) corresponding to the first vertical dashed line in panel (B), in bins of π/8. The number above “non-signif.” is the count of units whose coherence with pupil area was not significant at this frequency. (D) A thalamic unit phase histogram at 0.5 Hz (slow) corresponding to the second vertical dashed line in panel (B). The distribution is unimodal at both frequencies. (E-H) Same as (A-D) but for retrosplenial cortical (RSC) units recorded in our study (UoL dataset): 121 units from two recordings of an example animal in (E), and 635 units from 25 recordings in 12 animals in (F-H). The distribution is bimodal at both frequencies, with the positive mode more prominent. (I-L) Same as (A-D) but for dentate gyrus (DG) units recorded in our study (UoL dataset): 54 units from two recordings of an example animal in (I), and 284 units from 25 recordings in 12 animals in (J-L). The distribution is bimodal at both frequencies, with the negative mode more prominent.

**Table 5.** Modality of unit phase distributions in our recordings.

| **Brain area** | **Freq. (Hz)** | **Rayleigh Z** | **Rayleigh p** | **Modes** | **Excess mass U<sup>2</sup>** | **U<sup>2</sup> p** | **Peak θ (rad)** | **Mode mass** | **Res. mass** |
|---|---|---|---|---|---|---|---|---|---|
| Th | 0.05 | 1633.5 | <10<sup>−300</sup> | 1 | 0.0047 | >0.99 | 0.12 | 1.00 | 0.00 |
| Th | 0.5 | 1097.1 | <10<sup>−300</sup> | 1 | 0.0028 | >0.99 | 1.54 | 1.00 | 0.00 |
| RSC | 0.05 | 10.0 | 4.6×10<sup>−5</sup> | 2 | 0.0024 | >0.99 | 0.51/3.42 | 0.53/0.39 | 0.09 |
| RSC | 0.5 | 24.7 | 1.3×10<sup>−11</sup> | 2 | 0.0026 | >0.99 | 1.82/4.76 | 0.37/0.28 | 0.34 |
| DG | 0.05 | 18.7 | 5.0×10<sup>−9</sup> | 2 | 0.0036 | >0.99 | 0.59/3.53 | 0.30/0.65 | 0.06 |
| DG | 0.5 | 76.8 | 2.0×10<sup>−37</sup> | 2 | 0.0064 | >0.99 | 2.39/3.96 | 0.15/0.58 | 0.27 |

Th, thalamus. Rayleigh test for departure from uniformity; kernel density excess mass procedure (Fisher and Marron, 2001) for the number of modes (Modes), with the Watson U<sup>2</sup> goodness-of-fit statistic (Watson, 1961). U<sup>2</sup> p is the p value of that statistic for the fitted density: values close to 1 indicate a close fit, and the number of modes reported is the smallest for which it exceeded 0.95. Because each density is fitted to the data with which it is compared, these values do not test the number of modes. Mode mass is the excess mass attributable to each detected mode, in the order of the peaks; residual mass is 1 minus the summed mode masses, i.e. the fraction of the distribution not attributable to either mode. Peak phases are given on the interval [0, 2π). Each unit entered once, if its coherence with pupil area was significant at that frequency: 2,104 and 1,763 of 2,362 thalamic units at 0.05 and 0.5 Hz (44 recordings, 14 animals), 523 and 501 of 635 RSC units (25 recordings, 12 animals), and 228 and 226 of 284 DG units (25 recordings, 12 animals). For the DG at 0.5 Hz a single-mode solution was also acceptable (U<sup>2</sup> = 0.023, p = 0.97); the two-mode solution is reported for consistency with the remaining conditions.

The pooled maps showed a transition from unimodal to bimodal phase distributions as the positive fraction decreased. The distribution was unimodal in the thalamus (Figure 3B), bimodal in the RSC (Figure 3F), and bimodal with the negative mode dominant in the DG (Figure 3J). The transition is clearest in the phase histograms at 0.05 Hz (Figure 3C, G, K) and 0.5 Hz (Figure 3D, H, L). In every case the distributions departed from uniformity (Rayleigh test, p ≤ 4.6×10⁻⁵). The kernel density excess mass procedure distinguished the three areas. Thalamic distributions were described by a single mode at both frequencies, whereas RSC and DG distributions required two modes, separated by 2.9 rad at 0.05 Hz and by 1.6-2.9 rad at 0.5 Hz (Table 5).

The two modes did not account for the whole distribution. In the bimodal fits a residual of 0.06-0.34 of the distribution occupied phases that could not be assigned to either mode (Table 5), and it was larger at 0.5 Hz than at 0.05 Hz in both areas. Positive and negative subpopulations are therefore not sharply separated in phase: intermediate preferences are common, more so at 0.5 Hz.

### The positive fraction tracks the direction of firing rate change in a brain area

We next asked how the balance of the two subpopulations relates to the response of an area as a whole. We compared the medians and spreads of log₁₀-transformed firing rate distributions, pooled across all units of an area, between the most constricted and the most dilated pupil (Figure 4A-F).

**Figure 4.**
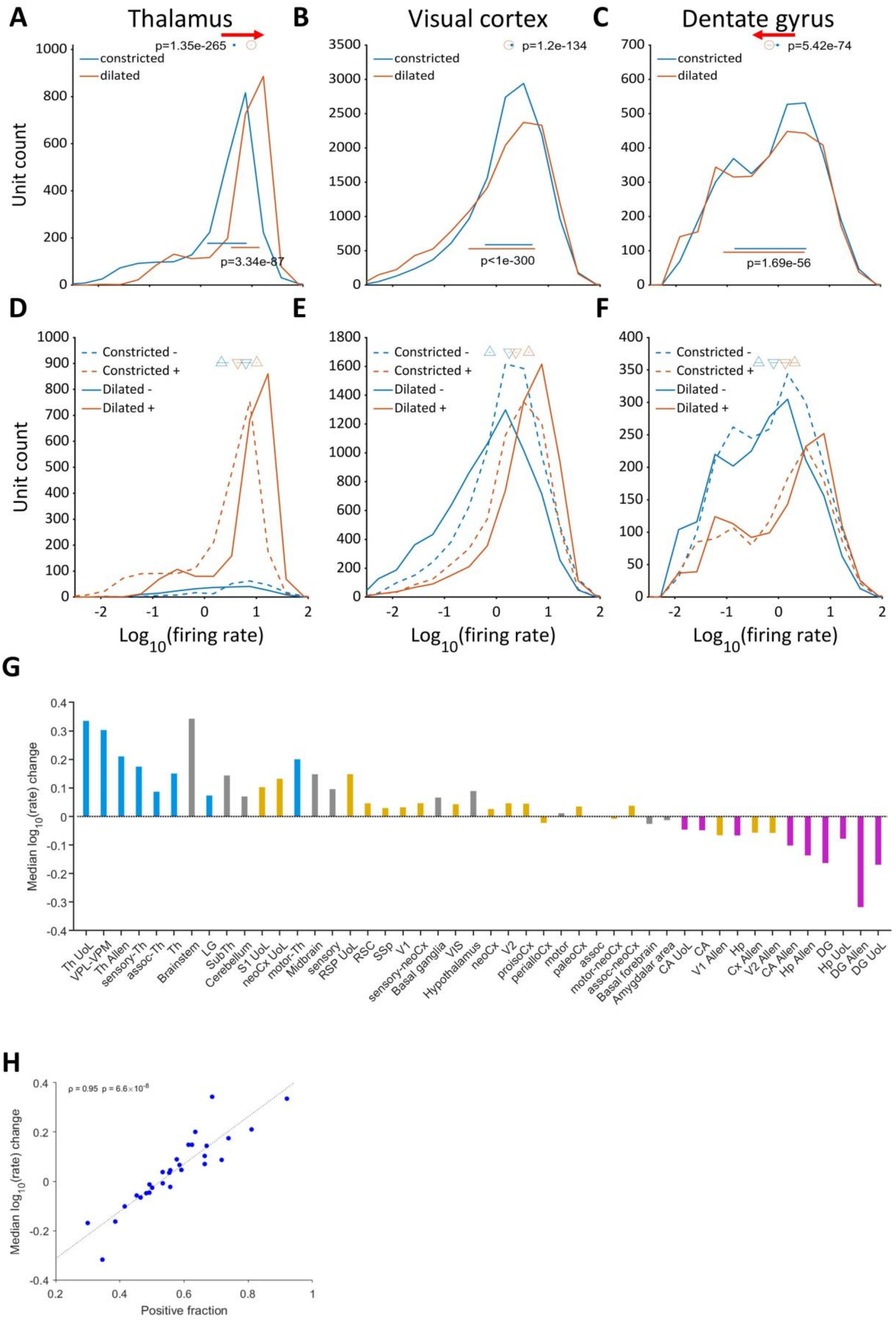
The overall firing rate change of a brain area with arousal tracks its positive fraction. (A) Log firing rate distribution of all thalamic units recorded in our study (UoL dataset) during the 12.5% of time when the pupil area was the smallest (constricted, blue) and the 12.5% when it was the largest (dilated, orange). Firing rates are spike counts in each state divided by the time spent in that state, which is one eighth of the analysed period (about 9 min at the median duration of our recordings, at most 225 s in the Allen dataset and 75 s or less in the IBL dataset); because these windows differ, spreads are not directly comparable between datasets. Units silent in a state are assigned log₁₀ = −3, outside the plotted range. Markers above the distributions show the medians with their distribution-free 95% confidence intervals (binomial order statistics), and the horizontal bars near the bottom the interquartile ranges (25th–75th percentiles). The upper p value is from the paired Wilcoxon signed-rank test of the shift between the two states, and the lower p value from the test of the change in spread. The red arrow indicates the increase in the firing rate of the thalamus from low to high arousal. (B) Same as (A) but for all visual cortical units in the Allen dataset, whose firing rate changes little in absolute terms from low to high arousal. (C) Same as (A) but for all units in the dentate gyrus in the IBL dataset. The red arrow indicates the decrease in the firing rate. (D) Same as (A) but with the distributions separated for units positively (+, orange) and negatively (−, blue) correlated with pupil area. Dashed lines show the constricted and solid lines the dilated state; downward and upward triangles mark the medians of the constricted and dilated states, respectively. (E) Same as (D) but for the visual cortical units in (B). (F) Same as (D) but for the dentate gyrus units in (C). (G) The change in log firing rate (dilated minus constricted median) in the 46 area groups of the three datasets (seven of our recordings and seven of the Allen dataset, with labels ending in UoL or Allen, and the 32 IBL area groups of Figure 2C), ordered from left to right by their positive fraction as in Figure 2 (UoL and Allen fractions as in Tables 2 and 3). Thalamic, cortical and hippocampal areas are blue, yellow and magenta, and all other groups grey. RSP UoL, neoCx UoL and Cx Allen are the RSC, Cortex and Visual cortex of Tables 2 and 3, and Hp UoL and Hp Allen the Hippocampus of the same tables. (H) The change in log firing rate is correlated with the positive fraction of the brain area (Spearman correlation coefficient ρ across the 29 non-overlapping area groups of the three datasets: 19 IBL, 5 UoL and 5 Allen groups; dotted line, linear fit).

Three patterns emerged. The first occurs in areas dominated by positively correlated units, principally sensory areas and areas low in the processing hierarchy such as the thalamus (Figure 4A, D; UoL dataset). With few negatively correlated units (Figure 4D), their overall firing rate rises with arousal (Figure 4A). In the thalamus, the median log firing rate increased from 0.654 in the constricted to 0.989 in the dilated state (Wilcoxon signed-rank test, n = 2,362 units, z = 34.8, p = 1.4×10⁻²⁶⁵). The spread of firing rates narrowed with increasing arousal (interquartile range 0.77 vs. 0.56; paired signed-rank test on absolute deviations from the median, z = 19.8, p = 3.3×10⁻⁸⁷). This is consistent with the near-absence of a negatively correlated population combined with the tendency of low-firing neurons to modulate their rates most strongly with brain state (Dearnley et al., 2023).

The second pattern occurs in areas where neither subpopulation dominates and which sit midway along the unimodal-transmodal gradient, such as the visual cortex in the Allen dataset (Figure 4B, E). Its median firing rate fell slightly with arousal (from 0.298 to 0.241; z = 24.7, p = 1.2×10⁻¹³⁴), in line with the suppression of spontaneous firing by arousal reported for visual cortex (Vinck et al., 2015). The spread of firing rates widened (interquartile range 0.92 vs. 1.28; z = 39.9, p < 10⁻³⁰⁰), as expected if the two subpopulations move in opposite directions and largely cancel.

The third pattern occurs at the transmodal end of the gradient, in areas where the negatively correlated subpopulation is prominent, as in the DG (Figure 4C, F). Their firing rate falls as arousal rises (median −0.013 vs. −0.176; z = 18.2, p = 5.4×10⁻⁷⁴). The spread of firing rates widened here too (interquartile range 1.41 vs. 1.59; z = 15.8, p = 1.7×10⁻⁵⁶), although less than in the visual cortex.

The changes in spread thus follow the balance between subpopulations. The interquartile range narrowed in the thalamus, where one population dominates, and widened in the two areas with a substantial negatively correlated population, most in the visual cortex, where the two populations are closest to balance (positive fraction 0.46). This is the pattern expected if the population activity of a region is the sum of two oppositely modulated groups. Because the three areas come from three datasets with state windows of different length (Figure 4), the comparison between them is qualitative.

To ask whether this pattern holds across the brain, we computed for every area the change in its median log firing rate from the constricted to the dilated state (Figure 4G, areas ordered by decreasing positive fraction). Areas with a large positive fraction increased their firing as arousal rose, whereas areas with a small positive fraction decreased it. Across the 29 non-overlapping area groups from the three datasets, the firing rate change was positively correlated with the positive fraction (Spearman ρ = 0.95, p = 6.6×10⁻⁸; Figure 4H). These firing rate patterns provide a likely cellular-level account of the TPN and TNN division and of its fluctuation with arousal: the direction in which the overall firing of an area changes with arousal follows from the balance of its two subpopulations.

### Slow and infra-slow activity in transmodal regions leads that in unimodal regions

If the balance of the two subpopulations varies systematically along the unimodal-transmodal axis, the timing of their activity may vary along the same axis. For the UoL and Allen datasets we therefore computed, for every thalamic unit, the coherence phase of its spiking with respect to the hippocampal and to the cortical population rates. Because both phases are measured in the same thalamic units, their difference reflects the relative timing of hippocampal and cortical activity without comparing the two areas through their own, different unit populations. The two phase samples were compared as independent samples (see Experimental design and statistical analysis). Phases were compared at 0.05 Hz (infra-slow) and 0.5 Hz (slow) in our own recordings and only at 0.5 Hz in the Allen dataset (Figures 5 and 6; Table 6). In the Allen dataset the removal of locomotion periods left continuous segments too short for reliable coherence estimates at 0.05 Hz.

**Figure 5.**
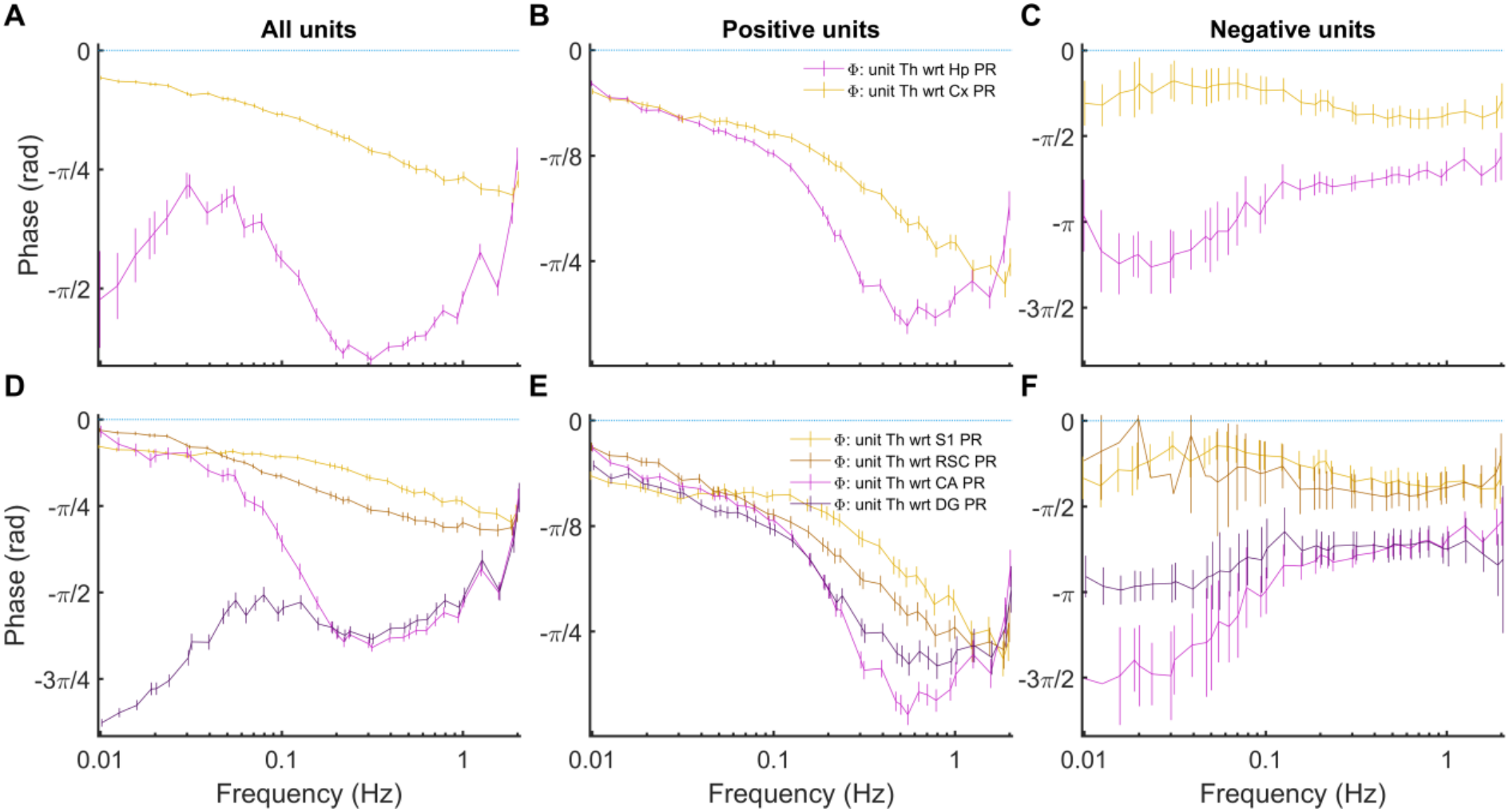
Phase leads and lags of slow and infra-slow activity follow the positive fraction gradient: UoL dataset. (A) Phases of thalamic unit spiking (circular mean ± 95% confidence interval) with respect to the population firing rates of the hippocampus (magenta) and the cortex (amber) across the infra-slow to slow frequency range (0.01–2 Hz), estimated by coherence analysis; positive phase indicates a lead relative to the reference signal. The dotted horizontal line marks zero phase. In the panel keys, Phi denotes phase, wrt “with respect to”, PR population rate, Th thalamus, Hp hippocampus and Cx cortex. Circular medians, quoted in the text for the bimodal joint population, are listed in Table 6. (B) Same as (A) but for units positively correlated with pupil area; their phases are measured with respect to the population rate of the positively correlated subpopulation of the reference area, not its total population rate (see Methods). (C) Same as (B) but for negatively correlated units and the negatively correlated subpopulation of the reference area. (D) Same as (A) but with respect to the population firing rates of S1 (amber), RSC (brown), CA (magenta) and DG (dark purple). (E) Same as (D) but for positively correlated units, referenced as in (B). (F) Same as (D) but for negatively correlated units, referenced as in (C). The upper ends of three error bars lie above the plotted range.

**Figure 6.**
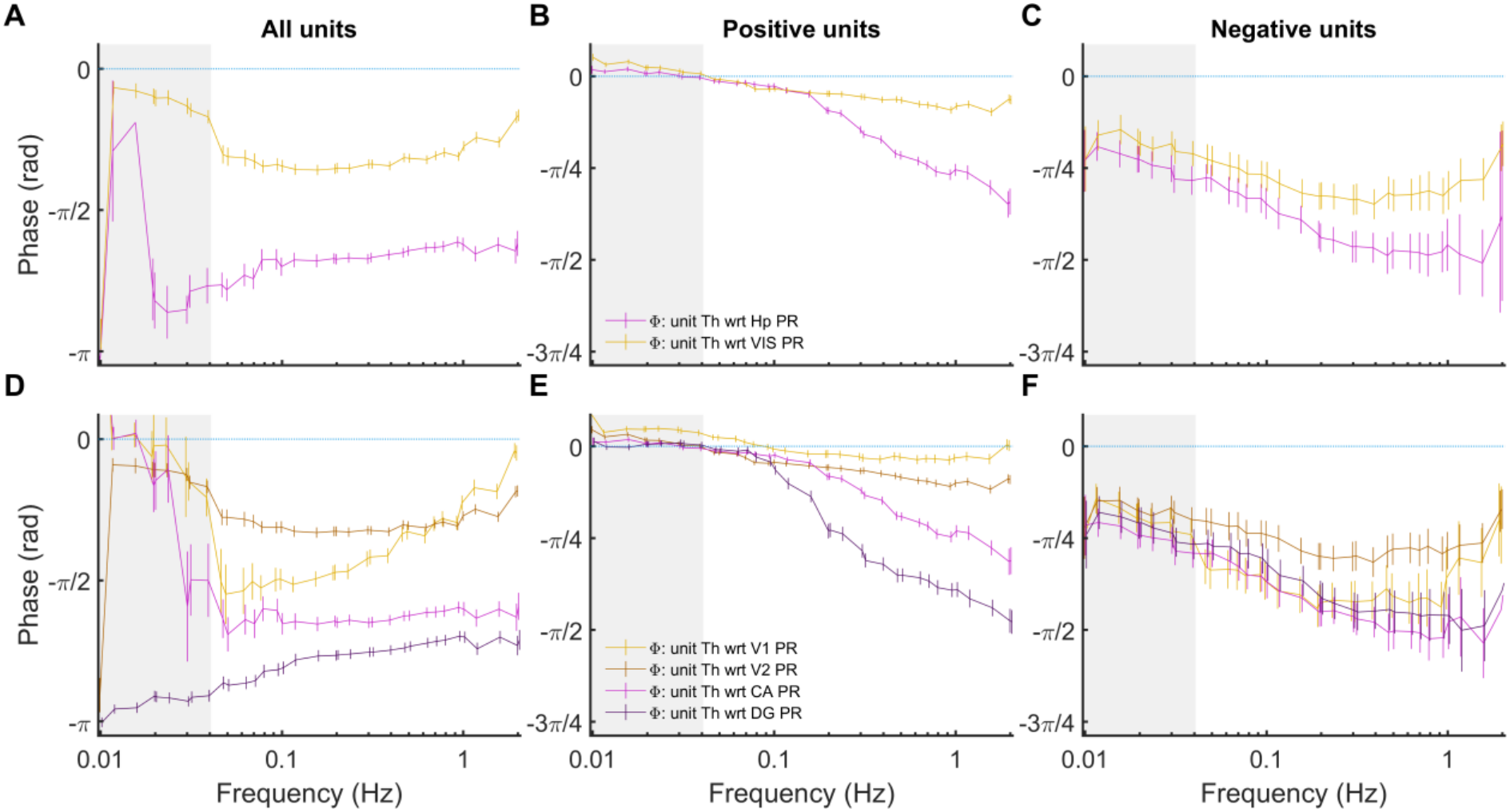
Phase leads and lags of slow and infra-slow activity follow the positive fraction gradient: Allen dataset. (A) Phases of thalamic unit spiking (circular mean ± 95% confidence interval) with respect to the population firing rates of the hippocampus (magenta) and the visual cortex (amber) across the infra-slow to slow frequency range (0.01–2 Hz); conventions as in Figure 5A. Circular medians, quoted in the text for the bimodal joint population, are listed in Table 6. In all panels, grey shading marks the frequencies at which more than half of the coherence analysis windows spanned a junction between joined locomotion-free periods, where estimates are unreliable (see Methods). (B) Same as (A) but for positively correlated units, referenced as in Figure 5B. (C) Same as (A) but for negatively correlated units, referenced as in Figure 5C. (D) Same as (A) but with respect to the population firing rates of V1 (amber), V2 (brown), CA (magenta) and DG (dark purple). (E) Same as (D) but for positively correlated units, referenced as in (B). (F) Same as (D) but for negatively correlated units, referenced as in (C).

**Table 6.**
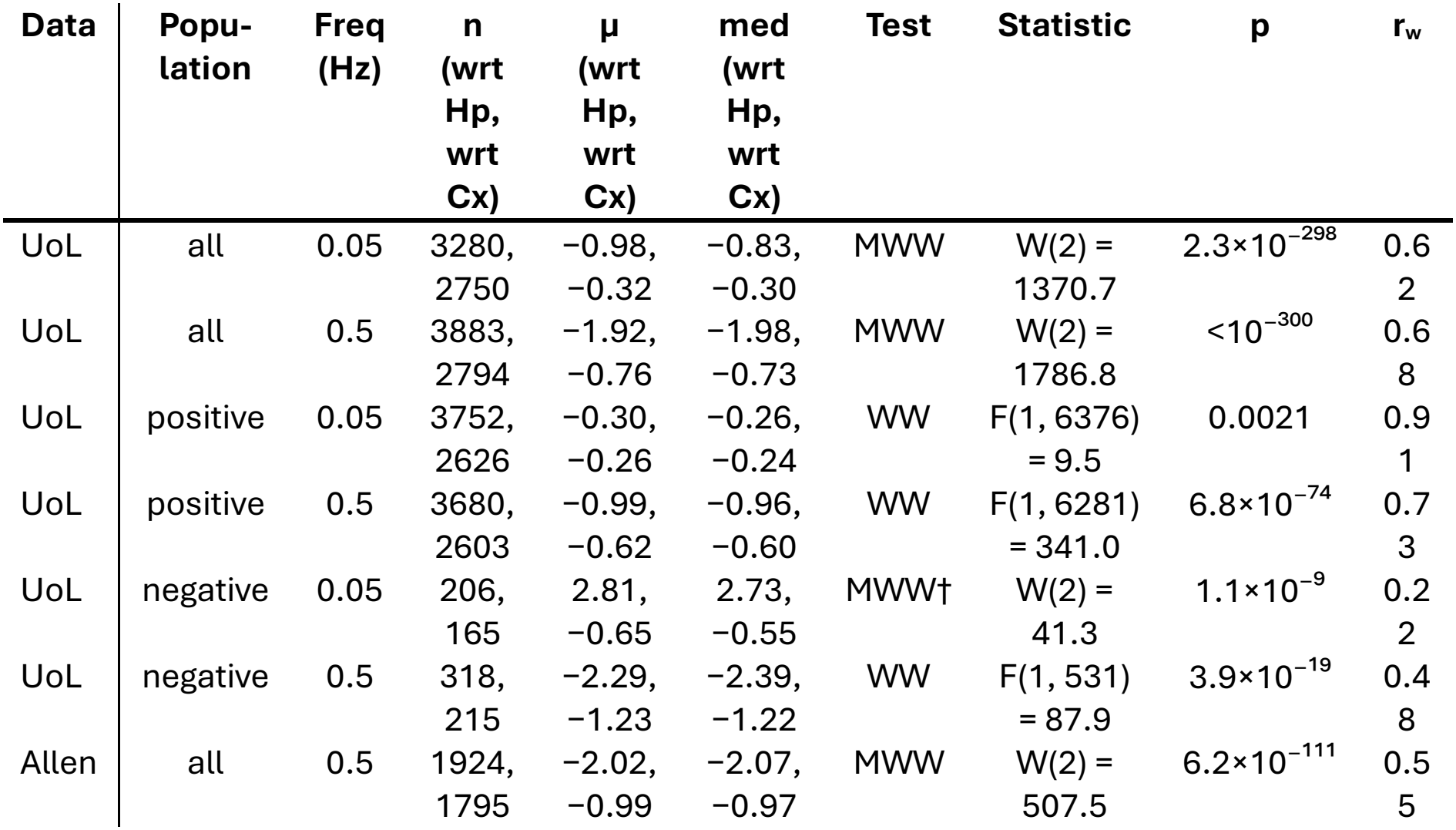
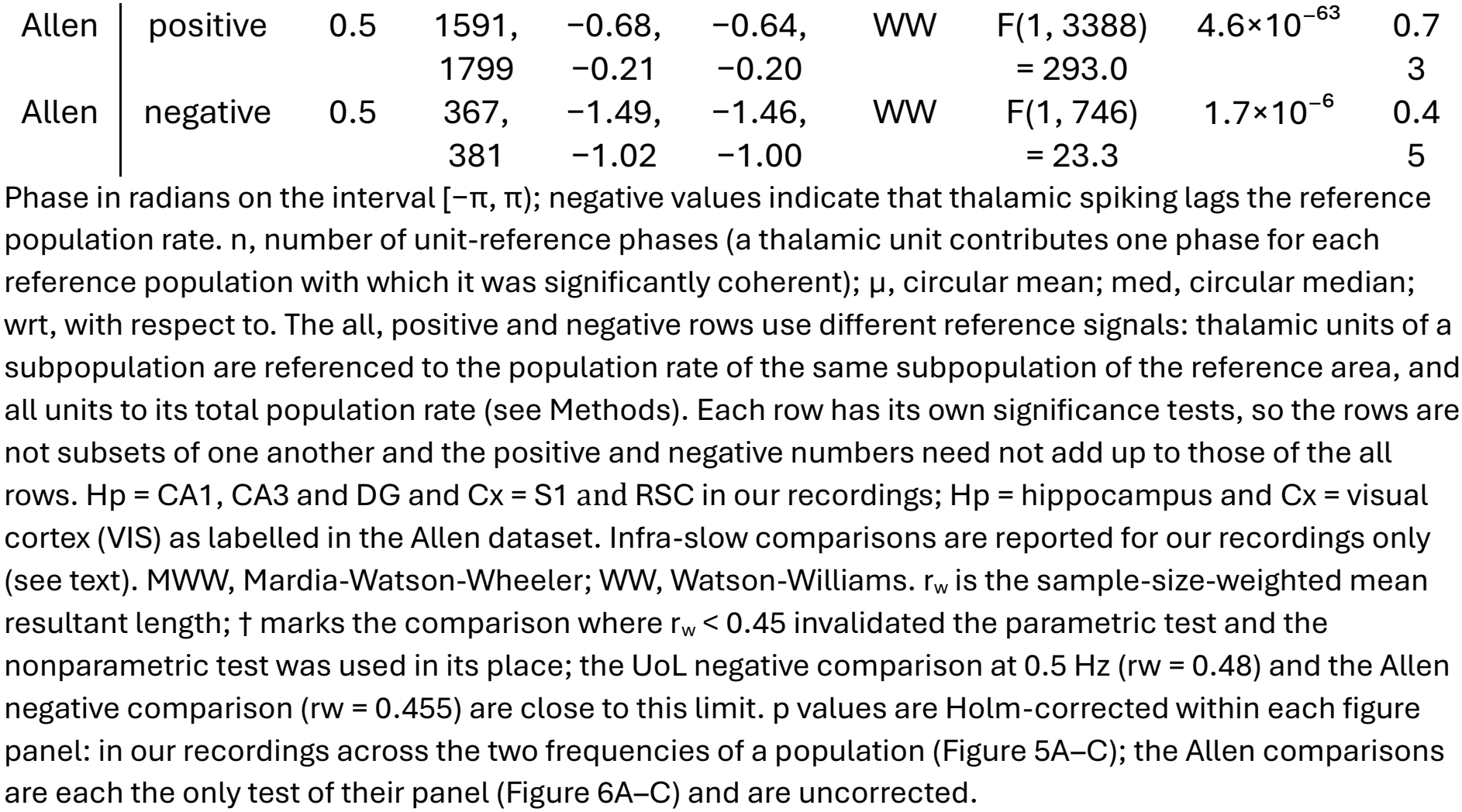
Relative timing of hippocampal and cortical activity measured in thalamic units.

| **Data** | **Popu-lation** | **Freq (Hz)** | **n (wrt Hp, wrt Cx)** | **µ (wrt Hp, wrt Cx)** | **med (wrt Hp, wrt Cx)** | **Test** | **Statistic** | **p** | **r<sub>w</sub>** |
|---|---|---|---|---|---|---|---|---|---|
| UoL | all | 0.05 | 3280, 2750 | −0.98, −0.32 | −0.83, −0.30 | MWW | W(2) = 1370.7 | 2.3×10<sup>−298</sup> | 0.62 |
| UoL | all | 0.5 | 3883, 2794 | −1.92, −0.76 | −1.98, −0.73 | MWW | W(2) = 1786.8 | <10<sup>−300</sup> | 0.68 |
| UoL | positive | 0.05 | 3752, 2626 | −0.30, −0.26 | −0.26, −0.24 | WW | F(1, 6376) = 9.5 | 0.0021 | 0.91 |
| UoL | positive | 0.5 | 3680, 2603 | −0.99, −0.62 | −0.96, −0.60 | WW | F(1, 6281) = 341.0 | 6.8×10<sup>−74</sup> | 0.73 |
| UoL | negative | 0.05 | 206, 165 | 2.81, −0.65 | 2.73, −0.55 | MWW† | W(2) = 41.3 | 1.1×10<sup>−9</sup> | 0.22 |
| UoL | negative | 0.5 | 318, 215 | −2.29, −1.23 | −2.39, −1.22 | WW | F(1, 531) = 87.9 | 3.9×10<sup>−19</sup> | 0.48 |
| Allen | all | 0.5 | 1924, 1795 | −2.02, −0.99 | −2.07, −0.97 | MWW | W(2) = 507.5 | 6.2×10<sup>−111</sup> | 0.55 |
| Allen | positive | 0.5 | 1591, 1799 | −0.68, −0.21 | −0.64, −0.20 | WW | F(1, 3388) = 293.0 | 4.6×10<sup>−63</sup> | 0.73 |
| Allen | negative | 0.5 | 367, 381 | −1.49, −1.02 | −1.46, −1.00 | WW | F(1, 746) = 23.3 | 1.7×10<sup>−6</sup> | 0.45 |

Phase in radians on the interval [−π, π); negative values indicate that thalamic spiking lags the reference population rate. n, number of unit-reference phases (a thalamic unit contributes one phase for each reference population with which it was significantly coherent); µ, circular mean; med, circular median; wrt, with respect to. The all, positive and negative rows use different reference signals: thalamic units of a subpopulation are referenced to the population rate of the same subpopulation of the reference area, and all units to its total population rate (see Methods). Each row has its own significance tests, so the rows are not subsets of one another and the positive and negative numbers need not add up to those of the all rows. Hp = CA1, CA3 and DG and Cx = S1 and RSC in our recordings; Hp = hippocampus and Cx = visual cortex (VIS) as labelled in the Allen dataset. Infra-slow comparisons are reported for our recordings only (see text). MWW, Mardia-Watson-Wheeler; WW, Watson-Williams. r<sub>w</sub> is the sample-size-weighted mean resultant length; † marks the comparison where r<sub>w</sub> < 0.45 invalidated the parametric test and the nonparametric test was used in its place; the UoL negative comparison at 0.5 Hz (rw = 0.48) and the Allen negative comparison (rw = 0.455) are close to this limit. p values are Holm-corrected within each figure panel: in our recordings across the two frequencies of a population (Figure 5A–C); the Allen comparisons are each the only test of their panel (Figure 6A–C) and are uncorrected.

In both datasets, thalamic spiking lagged hippocampal and cortical activity, and lagged the hippocampus by more than the cortex, placing the hippocampus ahead of the cortex and both ahead of the thalamus. For the joint population in our recordings, the median thalamic phase was −0.83 rad with respect to the hippocampus and −0.30 rad with respect to the cortex at 0.05 Hz, and −1.98 rad versus −0.73 rad at 0.5 Hz. The two phase distributions differed at both frequencies (W(2) = 1370.7, p = 2.3×10⁻²⁹⁸ and W(2) = 1786.8, p < 10⁻³⁰⁰). The Allen dataset showed the same ordering at 0.5 Hz (−2.07 vs. −0.97 rad; W(2) = 507.5, p = 6.2×10⁻¹¹¹). Part of the joint-population difference reflects composition, because the total population rate of an area sums two oppositely modulated components; the comparisons within subpopulations below do not depend on it. Together with the lead of thalamic units over the pupil (Table 5), this gives the order hippocampus-cortex-thalamus-pupil. The spiking cascades described in the Allen recordings followed the same order, beginning in the hippocampus and reaching the cortex before the thalamus, with pupil size following (Liu et al., 2021). The ordering was apparent across the full infra-slow to slow frequency range and not only at the sampled frequencies (Figures 5A and 6A; phases against the individual reference areas are shown in Figures 5D-F and 6D-F).

Under anaesthesia (Figure S2), the ordering at 0.5 Hz was different. Thalamic spiking led the hippocampal population rate (circular mean 0.48 rad; CA and DG references together) and was close to the cortical rates (0.10 rad for S1 and −0.21 rad for RSC), and hippocampal spiking lagged both the thalamic (−0.28 rad) and the cortical (−0.19 rad) rates. This pattern resembles the slow (<1 Hz) oscillation of non-rapid eye movement sleep, which emerges from interactions between neocortical networks and thalamic neurons (Crunelli and Hughes, 2010; Dervinis and Crunelli, 2024), and is consistent with slow activity arising in the thalamocortical system and reaching the hippocampus later. In the infra-slow range, by contrast, the ordering under anaesthesia was that of wakefulness. At 0.05 Hz thalamic spiking lagged the hippocampal population rate (−0.40 rad) and the cortical rates (−0.20 rad for S1 and −0.26 rad for RSC), and hippocampal spiking led the thalamic rate (0.56 rad). This ordering held between about 0.05 and 0.15 Hz, with a smaller thalamic lag relative to the hippocampus than during wakefulness, and the phases relative to the hippocampus changed sign between about 0.2 and 0.3 Hz.

The ordering also held within the positive subpopulation. The hippocampus-referenced phases lagged the cortex-referenced ones in the UoL dataset at both frequencies (0.05 Hz: F(1, 6376) = 9.5, p = 0.0021; 0.5 Hz: F(1, 6281) = 341.0, p = 6.8×10⁻⁷⁴) and in the Allen dataset (F(1, 3388) = 293.0, p = 4.6×10⁻⁶³; Figures 5B and 6B). For negatively correlated units, which were fewer and more dispersed in phase, the same difference was found in our recordings at 0.5 Hz (F(1, 531) = 87.9, p = 3.9×10⁻¹⁹) and in the Allen dataset (F(1, 746) = 23.3, p = 1.7×10⁻⁶; Figures 5C and 6C). In the Allen dataset these units lagged both the hippocampal (circular mean −1.49 rad) and the cortical population (−1.02 rad). At 0.05 Hz in our recordings the two phase samples of negative units also differed (W(2) = 41.3, p = 1.1×10⁻⁹; Mardia-Watson-Wheeler test because the distributions were too dispersed for the parametric test). However, the hippocampus-referenced phases of this small subpopulation lay close to ±π (circular mean 2.81 rad), whereas the cortex-referenced phases lagged by less than a quarter of a cycle (−0.65 rad), so no ordering can be inferred there. Being close to antiphase with one negative population rate but not with the other suggests that this subpopulation is heterogeneous at infra-slow frequencies. In the Allen dataset the ordering also held session by session. Among sessions with at least five significantly coherent units for both references, the hippocampus-referenced phase was the more negative in 16 of 18 sessions for all units (sign test, p = 0.0013), in 16 of 19 for positive units (p = 0.0044) and in 12 of 15 for negative units (p = 0.035). The phases of negatively correlated units were more dispersed than those of positively correlated units (sample-size-weighted mean resultant length r_w_, which ranges from 0 for uniformly spread phases to 1 for identical ones: 0.45 vs. 0.73 in the Allen dataset; Table 6).

We then asked whether the ordering generalises beyond these three areas, using the IBL dataset at 0.3 Hz, where each area’s phase is measured directly against pupil area. A slow rather than an infra-slow frequency was chosen because phase differences between areas tended to be larger at slow frequencies in our own recordings (Figure 5A; Table 6) and could be measured reliably only at slow frequencies in the Allen recordings. In the positive subpopulation, hippocampal spiking preceded neocortical spiking (F(1, 6486) = 14.6, p = 4.0×10⁻⁴), which in turn preceded thalamic spiking (F(1, 10836) = 92.7, p = 3.0×10⁻²¹). The phase distributions of the joint population and of the negative subpopulation differed between these areas, with medians in the same order (Figures 7A-C; Table 7). Areas were also grouped byfunctional type irrespective of anatomy (association areas here include the hippocampus, the amygdalar areas, the claustrum, and the periallocortex and proisocortex). Association areas preceded sensory areas in the positive subpopulation (F(1, 15145) = 142.1, p = 6.6×10⁻³²), whereas motor areas did not differ from sensory areas there (F(1, 8564) = 2.44, p = 0.12). The phase distributions of both differed from that of sensory areas in the joint population (median 1.76 and 1.92 vs. 1.26 rad; W(2) = 730.0, p = 1.2×10⁻¹⁵⁸ and W(2) = 296.6, p = 1.2×10⁻⁶⁴) and in the negative subpopulation (Figures 7A-C; Table 7). Association areas in turn preceded motor areas in the positive subpopulation (F(1, 8277) = 9.61, p = 0.0039). The phase distributions of the two also differed in the joint population, where the median of motor areas was the larger (1.92 vs. 1.76 rad, W(2) = 38.4, p = 4.5×10⁻⁹), and in the negative subpopulation (W(2) = 17.1, p = 2.0×10⁻⁴; Table 7). The functional and the anatomical contrasts overlap in part: the hippocampus and the amygdalar areas contributed more than a third of the units of the association type (Table S5), so the functional contrast may partly reflect the anatomical one.

**Figure 7.**
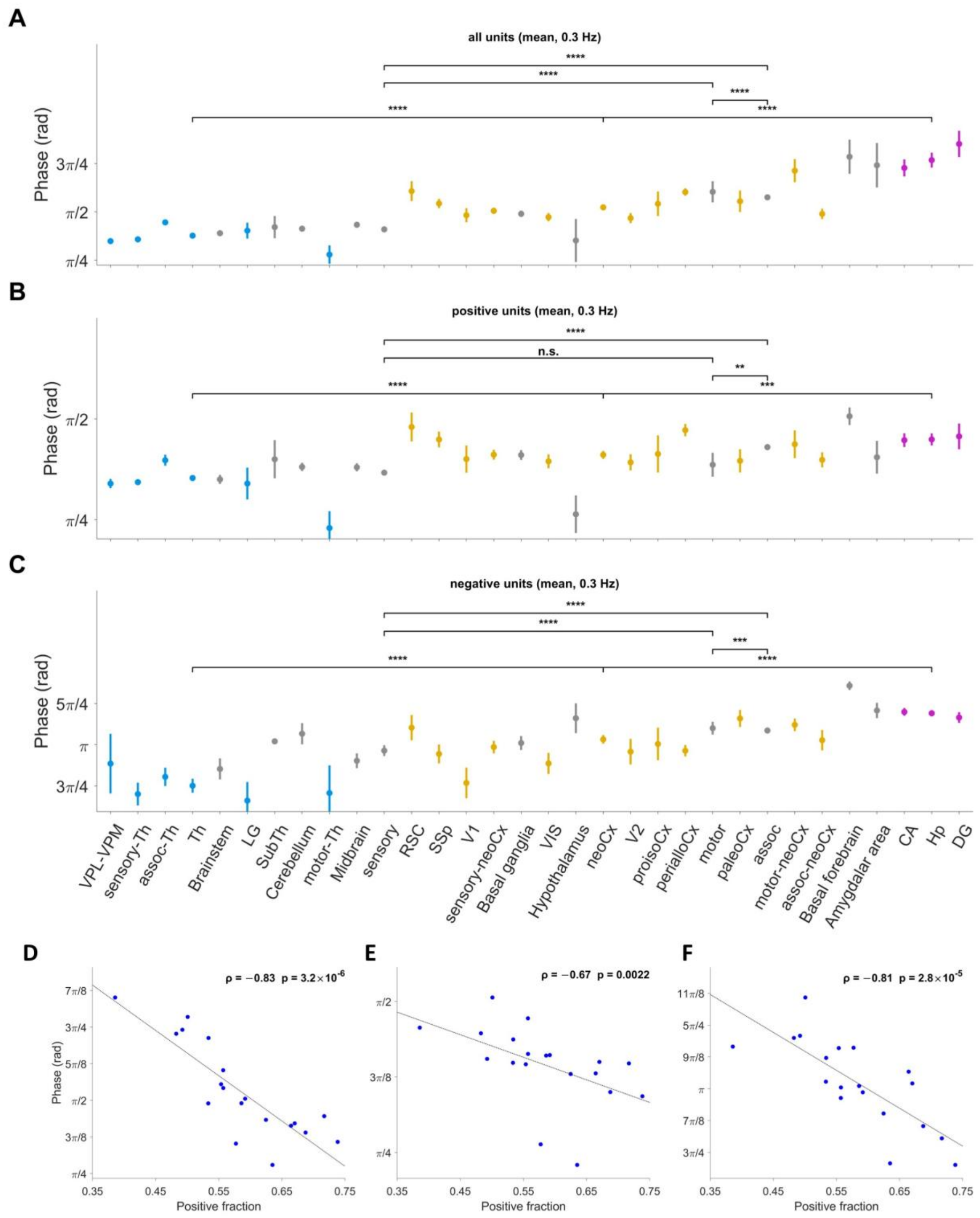
Phase leads and lags of slow activity follow the positive fraction gradient: IBL dataset. (A) Unit spiking phases (circular mean ± 95% confidence interval across units) with respect to pupil area at 0.3 Hz, estimated by coherence analysis; positive phase indicates a lead relative to pupil area. The 32 areas are ordered left to right by decreasing positive fraction and coloured as in Figure 2C (thalamus blue, cortex yellow, hippocampus magenta, all other groups grey). Asterisks denote the significance of Mardia-Watson-Wheeler tests comparing thalamus vs. neocortex, neocortex vs. hippocampus, sensory vs. association, sensory vs. motor, and association vs. motor areas, with p values Holm-corrected across the five comparisons of the panel (****p<0.0001). The y axis starts just below the lowest mean, so the lower ends of some confidence intervals are not shown. Circular medians, quoted in the text for the joint population, are listed in Table 7. (B) Same as (A) but for units positively correlated with pupil area. Comparisons use the parametric Watson-Williams test, or the Mardia-Watson-Wheeler test where the sample-size-weighted mean resultant length r_w_ across the two compared samples fell below 0.45 (see Methods; **p<0.01, ***p<0.001, ****p<0.0001; n.s., not significant). (C) Same as (A) but for units negatively correlated with pupil area (***p<0.001, ****p<0.0001). (D) The relationship between the positive fraction of different brain area groups (IBL dataset only; a non-overlapping subset of 19 area groups, distinct from the labels in (A–C) – see Table S4) and their mean phase lead relative to pupil area, for the joint population of units. The dotted line shows the linear-circular regression fit; ρ and p on the panel are Spearman’s rank correlation coefficient and its significance. (E) Same as (D) but for positive units only. (F) Same as (D) but for negative units only.

**Table 7.** Phase ordering in the IBL dataset at 0.3 Hz relative to pupil area.

| **Comparison** | **Population** | **n** | **µ** | **med** | **Test** | **Statistic** | **p** | **r<sub>w</sub>** |
|---|---|---|---|---|---|---|---|---|
| Hp vs. neoCx | all | 3620, 7072 | 2.41, 1.64 | 2.30, 1.61 | MWW | W(2) = 136.3 | 5.2×10<sup>−30</sup> | 0.29 |
| Hp vs. neoCx | positive | 1957, 4531 | 1.41, 1.29 | 1.41, 1.30 | WW | F(1, 6486) = 14.6 | 4.0×10<sup>−4</sup> | 0.54 |
| Hp vs. neoCx | negative | 1663, 2541 | −2.54, −3.04 | −2.46, −2.97 | MWW† | W(2) = 114.4 | 7.3×10<sup>−25</sup> | 0.42 |
| neoCx vs. Th | all | 7072, 7440 | 1.64, 1.18 | 1.61, 1.14 | MWW | W(2) = 852.9 | 3.1×10<sup>−185</sup> | 0.48 |
| neoCx vs. Th | positive | 4531, 6307 | 1.29, 1.11 | 1.30, 1.08 | WW | F(1, 10836) = 92.7 | 3.0×10<sup>−21</sup> | 0.65 |
| neoCx vs. Th | negative | 2541, 1133 | −3.04, 2.36 | −2.97, 2.31 | MWW† | W(2) = 91.2 | 6.2×10<sup>−20</sup> | 0.34 |
| Association vs. sensory | all | 12063, 10104 | 1.81, 1.29 | 1.76, 1.26 | MWW | W(2) = 730.0 | 1.2×10<sup>−158</sup> | 0.39 |
| Association vs. sensory | positive | 7430, 7717 | 1.35, 1.15 | 1.35, 1.14 | WW | F(1, 15145) = 142.1 | 6.6×10<sup>−32</sup> | 0.61 |
| Association vs. sensory | negative | 4633, 2387 | −2.87, 3.03 | −2.80, 3.07 | MWW† | W(2) = 51.3 | 2.2×10<sup>−11</sup> | 0.35 |
| Motor vs. sensory | all | 1426, 10104 | 1.90, 1.29 | 1.92, 1.26 | MWW | W(2) = 296.6 | 1.2×10<sup>−64</sup> | 0.46 |
| Motor vs. sensory | positive | 849, 7717 | 1.21, 1.15 | 1.20, 1.14 | WW | F(1, 8564) = 2.44 | 0.12 | 0.65 |
| Motor vs. sensory | negative | 577, 2387 | −2.83, 3.03 | −2.69, 3.07 | MWW† | W(2) = 51.2 | 2.2×10<sup>−11</sup> | 0.32 |
| Association vs. motor | all | 12063, 1426 | 1.81, 1.90 | 1.76, 1.92 | MWW | W(2) = 38.4 | 4.5×10<sup>−9</sup> | 0.29 |
| Association vs. motor | positive | 7430, 849 | 1.35, 1.21 | 1.35, 1.20 | WW | F(1, 8277) = 9.61 | 0.0039 | 0.54 |
| Association vs. motor | negative | 4633, 577 | −2.87, −2.83 | −2.80, −2.69 | MWW† | W(2) = 17.1 | 2.0×10<sup>−4</sup> | 0.39 |

Phases are relative to pupil area (positive values: spiking leads). n, µ, med, tests and rw as in Table 6; the joint population (all) comprises the positive and the negative units. Hp, hippocampus (CA1, CA2, CA3, DG, fasciola cinerea and induseum griseum); neoCx, neocortex; Th, thalamus; functional groups as defined in the Methods and Table S1. The positive comparisons of Hp vs. neoCx and association vs. motor (rw = 0.54 in both) are the closest to the limit of 0.45. p values are Holm-corrected across the five comparisons of each population, which are shown in one panel of Figure 7A–C.

Finally, we related phase directly to the cellular gradient established earlier. Across the 19 non-overlapping area groups of the IBL dataset with at least 10 recordings, areas with a larger positive fraction had a smaller phase lead relative to pupil area. This held in the joint population (Spearman ρ = −0.83, p = 3.2×10⁻⁶; Figure 7D), the positive subpopulation (ρ = −0.67, p = 0.0022; Figure 7E) and the negative subpopulation (ρ = −0.81, p = 2.8×10⁻⁵; Figure 7F). Because the relationship held within each subpopulation, the timing gradient is not simply a consequence of regional differences in the proportions of the two populations. Regional differences in the timing of the Allen spiking cascades have been attributed to such differences in proportion, although there too delays were found within each population: leading neurons fired earlier in the hippocampus than in the visual cortex, and lagging neurons earlier in the visual cortex than in the thalamus (Liu et al., 2021). The timing gradient and the compositional gradient therefore run in parallel, with transmodal regions both richest in negatively correlated units and showing the largest phase lead.

## Discussion

Across the mouse brain, the timing of regional spiking followed the balance of two opposing neuronal populations. The task-positive and task-negative networks are usually described as two systems that occupy different parts of the brain and suppress one another (Anticevic et al., 2012; Fornito et al., 2012). Yet across three independent datasets and more than a hundred animals, every region we sampled contained units whose firing rose and units whose firing fell with arousal, confirming a coexistence first described in brain-wide recordings (Stringer et al., 2019) and since found in the Allen recordings (Liu et al., 2021) and with whisking as the index of arousal (Landemard et al., 2026). What varies is their proportion, which changes systematically along the unimodal-transmodal axis. On this account, TPN and TNN may not be separate sets of regions but two neuronal populations present everywhere in different proportions, and the network-level phenomenon is what that mixture looks like when averaged over a voxel.

Anticorrelation between TPN and TNN in human fMRI (Fox et al., 2005; Fransson, 2005) is generally read as evidence that one system inhibits the other. If both populations are present everywhere, no such interaction is required: a region dominated by positively correlated neurons will show a net increase in activity when arousal rises and a region with a large negatively correlated fraction a net decrease, so the two appear anticorrelated at the macroscopic scale without exchanging a single spike. Landemard et al. (2026) showed this directly for blood volume: the summed contributions of the two opposing populations predicted it across brain states. The correspondence between an area’s positive fraction and the direction of its firing rate change makes this concrete. Most areas increased their firing with arousal (Figure 4G); removing the mean across areas, as global signal regression does in fMRI, where it may contribute to the anticorrelation (Gohel and Biswal, 2015), would divide them more evenly into areas whose activity rises and areas whose activity falls.

The mapping onto human networks is not one to one, however. In human resting-state fMRI, pupil dilation accompanies reduced activity in visual and sensorimotor cortex (Yellin et al., 2015; Schneider et al., 2016), whereas sensory areas held the largest positive fractions in our data, and the human task-positive network combines association with sensory and motor cortex. The two populations should therefore not be equated with the regions of the two networks: arousal can suppress spontaneous firing in sensory cortex without movement, as in the Allen visual cortex, and a haemodynamic signal need not weight the two populations as a count of units does.

Two further observations are consistent with a mixture rather than a single population whose modulation changes sign across the brain. First, arousal widened the distribution of firing rates where the two populations are more nearly balanced, whereas a homogeneous population would mainly shift it; counting noise at low rates may also contribute. Second, phase distributions had two modes; these were broad and overlapping, so the subpopulations are not discrete classes.

As for timing, hippocampal spiking led cortical spiking, which led thalamic spiking, which led the pupil. The ordering held in all three datasets, in the positive subpopulation and, wherever its direction could be resolved, in the negative one, and reappeared when areas were grouped by function, with association and motor areas leading sensory ones. In awake humans, resting-state fMRI activity instead propagates mostly from unimodal to transmodal cortex (Gu et al., 2021; Raut et al., 2021), whereas the hippocampus leads the neocortex (Mitra et al., 2016).

Such aggregate signals sum both subpopulations, however, so the subpopulation that dominates a signal may determine its apparent direction. Most informatively, timing and composition are quantitatively related: across area groups, the larger an area’s positive fraction, the smaller its phase lead.

How that relationship should be read is less obvious. A phase lead is commonly taken as evidence of driving, and on that reading the transmodal apex initiates a wave of activity that propagates down the hierarchy. But an equally consistent account requires no propagation: if a global arousal-related drive reaches all areas almost simultaneously, areas whose neurons respond more to the rate of change of that drive than to its level, acting more like differentiators, will lead areas whose neurons follow the drive more faithfully.

A well-established mechanism can produce this pattern: neurons adapt over a broad range of timescales, and such multi-timescale adaptation can be described as fractional-order differentiation, which advances the phase of a time-varying input by a roughly constant amount across the frequency range spanned by the adaptation processes (Lundstrom et al., 2008; Pozzorini et al., 2013; Lundstrom, 2015; Lundstrom and Richner, 2023). Our phase spectra have that character, varying only slowly with frequency rather than as the fixed time offset a conduction delay would produce. Similarly, when whisker stimulation was modulated by a slow envelope, barrel cortex neurons led the envelope by about three times the phase of thalamic neurons (Lundstrom et al., 2010), the cortex-before-thalamus relationship we observe, but under an externally imposed input.

Adaptation and anatomy may be linked by the hierarchy of intrinsic timescales, which lengthens from sensory to transmodal areas (Murray et al., 2014; Runyan et al., 2017; Gao et al., 2020; Spitmaan et al., 2020). If, as we propose, an area’s intrinsic timescale partly reflects the timescales over which its neurons adapt, then, at the infra-slow and slow frequencies we examined, transmodal neurons would operate within their adaptive range and act as differentiators, while sensory neurons, whose adaptation lies at faster timescales, would behave more as followers. We develop this framework elsewhere (Dervinis et al., 2026). This suggests a test: propagation along a fixed anatomical route should preserve the ordering at any frequency, whereas adaptation should invert it at fast timescales, where sensory areas differentiate and transmodal areas do not. We did not examine that range. Wide-field calcium imaging in mice reports opposite propagation directions in the infra-slow and delta bands (Mitra et al., 2018), as the adaptation account predicts, although propagation in frequency-specific directions would look the same.

This distinction matters for what initiates transitions between states. On the propagation reading, our data locate the earliest activity not in the salience network, to which influential proposals assign the switch (Sridharan et al., 2008; Menon and Uddin, 2010; Menon, 2023), but at the transmodal apex. The hippocampus, with the largest negatively correlated fraction and one of the greatest phase leads, is the strongest candidate, consistent with the coupling between hippocampal fluctuations and DMN dynamics (Andrews-Hanna et al., 2010; Kaplan et al., 2016). But if the phase gradient reflects filtering rather than propagation, the search for a switching region may be misconceived: the transition would be a property of the whole system responding to a common drive.

Several limitations apply. Our own recordings were concentrated in somatosensory cortex, retrosplenial cortex, hippocampus and thalamus; the anatomical breadth came from the IBL dataset, a cross-sectional survey rather than a simultaneous multi-region recording, so within-session coordination across the full hierarchy remains untested. All recordings were made in head-fixed, quietly resting mice, leaving the gradient unexamined in freely moving animals.

Movements other than locomotion (whisking, licking, wheel turns), drowsiness and hippocampal sharp-wave ripples were not scored and may contribute to the measured coupling. Units were treated as independent observations, and sessions and animals contributed to more than one area group, so the tests are not fully independent.

The classification is also coarser than the phenomenon. Pupil area is an aggregate index: it couples closely to LC activity (Joshi et al., 2016) but also tracks cholinergic activity (Reimer et al., 2016) and follows activation of dorsal raphe serotonergic neurons (Cazettes et al., 2021), so we cannot attribute the negatively correlated population to any one system, nor distinguish active inhibition from withdrawal of excitatory drive. Arousal and locomotion also make distinct contributions to cortical state that pupil alone cannot separate (Vinck et al., 2015). Units were assigned by the sign of a single zero-lag correlation, although coupling strength and phase can differ across timescales within the same neuron (Okun et al., 2019), and the negative subpopulation is small in several areas, so its phase estimates are less certain. Most importantly, nothing here is causal: simultaneous multi-area recording with targeted perturbation would be needed to settle whether transmodal regions lead in any sense stronger than phase.

This study changes the level at which a familiar phenomenon is described. Our data suggest that the task-positive and task-negative modes may correspond not to two networks but to two ways of responding to global state, present together in every region we sampled and differing in proportion; and that the timing of regional activity varies along the same axis as that proportion, as multi-timescale adaptation would predict. Whether this makes transmodal cortex the source of slow state transitions or merely the place where they are most sharply differentiated is a question the present data pose but do not answer.

## Acknowledgements

This study was supported by the Academy of Medical Sciences and Wellcome Trust (SBF002\1045) and BBSRC (BB/P020607/1). Claude (Anthropic), a large language model, was used to improve the clarity of the text and to assist with writing analysis code; the authors checked all content and take full responsibility for it.

## Supplemental Figures

**Figure S1.**
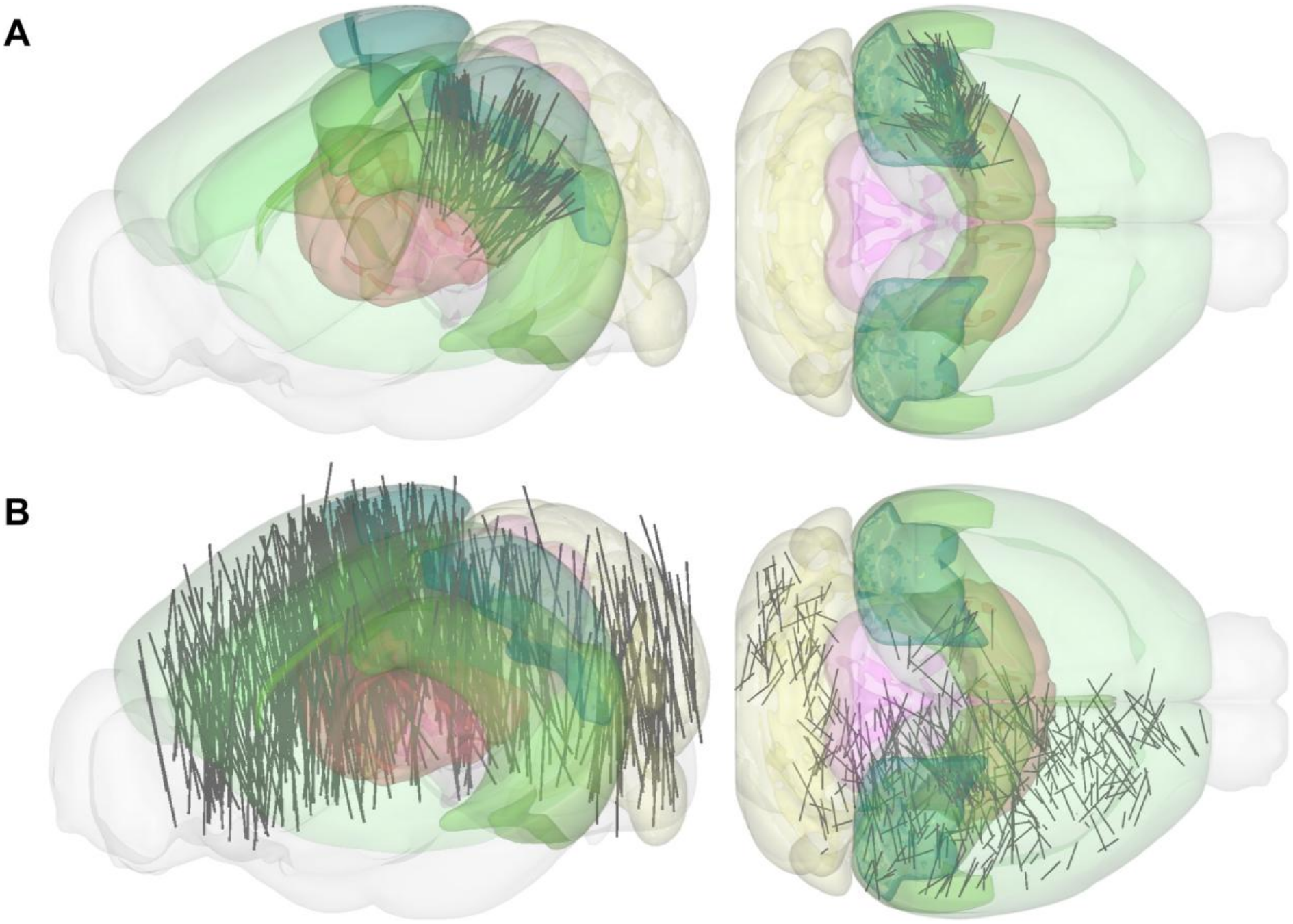
Recording setup of two additional publicly available datasets. (A) Probe tracks in the 22 analysed recording sessions of the Functional Connectivity stimulus set of the Allen dataset, drawn in the Allen Common Coordinate Framework (CCF) mouse brain (left, oblique view; right, dorsal view with anterior to the right). Each line is fitted through the CCF positions of the analysed units recorded along one probe and spans those units (124 probes; two further probes that contributed units have no CCF coordinates in the dataset). (B) As (A), for the 479 analysed probe insertions of the IBL dataset (310 sessions). Each line is fitted through the positions of the recording sites of the analysed units of one insertion and spans those units.

**Figure S2.**
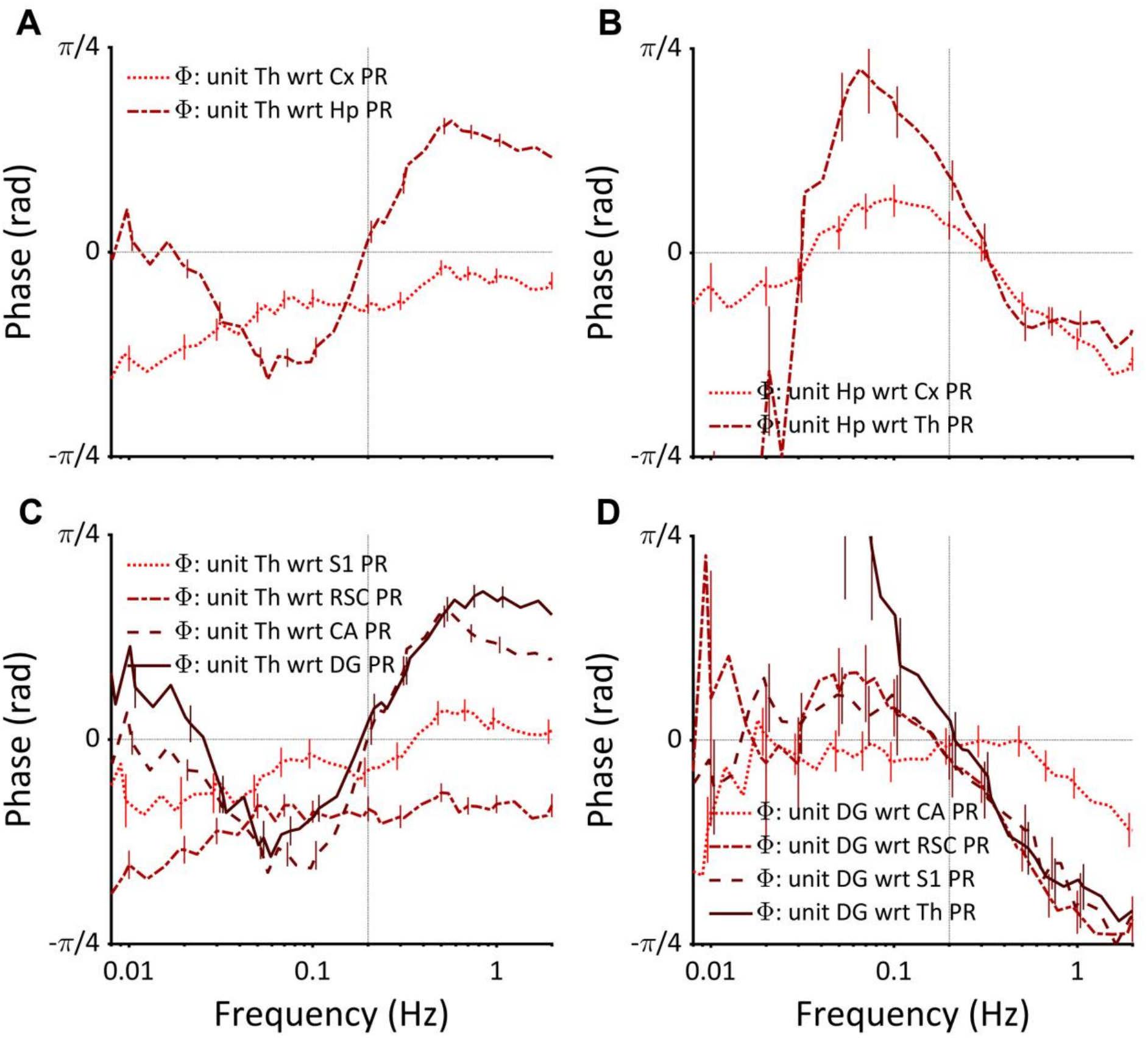
Phase leads and lags of neural activity during anaesthesia: the slow pattern resembles sleep dynamics, whereas the infra-slow pattern resembles that of wakefulness. (A) Thalamic unit spiking activity phases with respect to the population firing rate in the cortex and the hippocampus (CA fields and dentate gyrus together). Between about 0.03 and 0.15 Hz thalamic spiking lags both population rates, as during wakefulness (Figure 5A); above about 0.2 Hz it leads the hippocampal rate. (B) Hippocampal (CA fields and dentate gyrus) unit spiking activity phases with respect to the population firing rate in the cortex and the thalamus. (C) Thalamic unit spiking activity phases with respect to the population firing rate in S1, RSC, CA, and DG. (D) Dentate gyrus unit spiking activity phases with respect to the population firing rate in the CA fields of the hippocampus, RSC, S1, and the thalamus.

## Supplemental Tables

**Table S1.** Anatomical group and functional type of the brain regions recorded in the IBL dataset. Each of the 268 brain regions recorded in the IBL dataset, labelled with the IBL’s Beryl mapping of the Allen Common Coordinate Framework (CCF), was assigned to one of 16 anatomical groups. Regions of the thalamus, cortex and hippocampus, the amygdalar areas and the claustrum were also assigned a sensory, motor or association functional type (see Brain area grouping in the Methods); all other regions are unclassified, as are the thalamic reticular (RT) and peripeduncular (PP) nuclei and, in the hippocampal group, the fasciola cinerea (FC) and the induseum griseum (IG). The labels root and void mark recording sites without a region assignment (Unassigned).

| **Acronym** | **Full name** | **Anatomical group** | **Functional type** |
|---|---|---|---|
| AAA | Anterior amygdalar area | Amygdalar areas | association |
| ACAd | Anterior cingulate area, dorsal part | Neocortex | association |
| ACAv | Anterior cingulate area, ventral part | Neocortex | association |
| ACB | Nucleus accumbens | Basal ganglia | unclassified |
| AD | Anterodorsal nucleus | Thalamus | association |
| AHN | Anterior hypothalamic nucleus | Hypothalamus | unclassified |
| AId | Agranular insular area, dorsal part | Proisocortex | association |
| AIp | Agranular insular area, posterior part | Proisocortex | association |
| AIv | Agranular insular area, ventral part | Proisocortex | association |
| AM | Anteromedial nucleus | Thalamus | association |
| ANcr1 | Crus 1 | Cerebellum | unclassified |
| ANcr2 | Crus 2 | Cerebellum | unclassified |
| AOB | Accessory olfactory bulb | Paleocortex | sensory |
| AON | Anterior olfactory nucleus | Paleocortex | sensory |
| AP | Area postrema | Brainstem | unclassified |
| APN | Anterior pretectal nucleus | Midbrain | unclassified |
| APr | Area prostriata | Neocortex | association |
| AT | Anterior tegmental nucleus | Midbrain | unclassified |
| AUDd | Dorsal auditory area | Neocortex | sensory |
| AUDp | Primary auditory area | Neocortex | sensory |
| AUDpo | Posterior auditory area | Neocortex | sensory |
| AUDv | Ventral auditory area | Neocortex | sensory |
| AV | Anteroventral nucleus of thalamus | Thalamus | association |
| AVP | Anteroventral preoptic nucleus | Hypothalamus | unclassified |
| BLA | Basolateral amygdalar nucleus | Amygdalar areas | association |
| BMA | Basomedial amygdalar nucleus | Amygdalar areas | association |
| BST | Bed nuclei of the stria terminalis | Basal forebrain | unclassified |
| CA1 | Field CA1 | Hippocampus | association |
| CA2 | Field CA2 | Hippocampus | association |
| CA3 | Field CA3 | Hippocampus | association |
| CEA | Central amygdalar nucleus | Amygdalar areas | association |
| CENT2 | Lobule II | Cerebellum | unclassified |
| CENT3 | Lobule III | Cerebellum | unclassified |
| CL | Central lateral nucleus of the thalamus | Thalamus | association |
| CLA | Claustrum | Claustrum | association |
| CLI | Central linear nucleus raphe | Midbrain | unclassified |
| CM | Central medial nucleus of the thalamus | Thalamus | association |
| COAa | Cortical amygdalar area, anterior part | Amygdalar areas | association |
| COAp | Cortical amygdalar area, posterior part | Amygdalar areas | association |
| COPY | Copula pyramidis | Cerebellum | unclassified |
| CP | Caudoputamen | Basal ganglia | unclassified |
| CS | Superior central nucleus raphe | Brainstem | unclassified |
| CU | Cuneate nucleus | Brainstem | unclassified |
| CUL4 5 | Lobules IV-V | Cerebellum | unclassified |
| CUN | Cuneiform nucleus | Midbrain | unclassified |
| DCO | Dorsal cochlear nucleus | Brainstem | unclassified |
| DEC | Declive (VI) | Cerebellum | unclassified |
| DG | Dentate gyrus | Hippocampus | association |
| DMH | Dorsomedial nucleus of the hypothalamus | Hypothalamus | unclassified |
| DMX | Dorsal motor nucleus of the vagus nerve | Brainstem | unclassified |
| DN | Dentate nucleus | Cerebellum | unclassified |
| DP | Dorsal peduncular area | Neocortex | association |
| DR | Dorsal nucleus raphe | Midbrain | unclassified |
| DT | Dorsal terminal nucleus of the accessory optic tract | Midbrain | unclassified |
| DTN | Dorsal tegmental nucleus | Brainstem | unclassified |
| ECT | Ectorhinal area | Proisocortex | association |
| ECU | External cuneate nucleus | Brainstem | unclassified |
| ENTl | Entorhinal area, lateral part | Periallocortex | association |
| ENTm | Entorhinal area, medial part, dorsal zone | Periallocortex | association |
| EPd | Endopiriform nucleus, dorsal part | Amygdalar areas | association |
| EPv | Endopiriform nucleus, ventral part | Amygdalar areas | association |
| EW | Edinger-Westphal nucleus | Midbrain | unclassified |
| Eth | Ethmoid nucleus of the thalamus | Thalamus | association |
| FC | Fasciola cinerea | Hippocampus | unclassified |
| FL | Flocculus | Cerebellum | unclassified |
| FN | Fastigial nucleus | Cerebellum | unclassified |
| FOTU | Folium-tuber vermis (VII) | Cerebellum | unclassified |
| FRP | Frontal pole, cerebral cortex | Neocortex | association |
| FS | Fundus of striatum | Basal ganglia | unclassified |
| GPe | Globus pallidus, external segment | Basal ganglia | unclassified |
| GPi | Globus pallidus, internal segment | Basal ganglia | unclassified |
| GR | Gracile nucleus | Brainstem | unclassified |
| GRN | Gigantocellular reticular nucleus | Brainstem | unclassified |
| GU | Gustatory areas | Neocortex | sensory |
| HATA | Hippocampo-amygdalar transition area | Amygdalar areas | association |
| I5 | Intertrigeminal nucleus | Brainstem | unclassified |
| IA | Intercalated amygdalar nucleus | Amygdalar areas | association |
| IAD | Interanterodorsal nucleus of the thalamus | Thalamus | association |
| IAM | Interanteromedial nucleus of the thalamus | Thalamus | association |
| IC | Inferior colliculus | Midbrain | unclassified |
| ICB | Infracerebellar nucleus | Brainstem | unclassified |
| IG | Indusium griseum | Hippocampus | unclassified |
| IGL | Intergeniculate leaflet of the lateral geniculate complex | Thalamus | sensory |
| ILA | Infralimbic area | Neocortex | association |
| IMD | Intermediodorsal nucleus of the thalamus | Thalamus | association |
| IO | Inferior olivary complex | Brainstem | unclassified |
| IP | Interposed nucleus | Cerebellum | unclassified |
| IPN | Interpeduncular nucleus | Midbrain | unclassified |
| IRN | Intermediate reticular nucleus | Brainstem | unclassified |
| ISN | Inferior salivatory nucleus | Brainstem | unclassified |
| IntG | Intermediate geniculate nucleus | Thalamus | sensory |
| LA | Lateral amygdalar nucleus | Amygdalar areas | association |
| LAV | Lateral vestibular nucleus | Brainstem | unclassified |
| LC | Locus coeruleus | Brainstem | unclassified |
| LD | Lateral dorsal nucleus of thalamus | Thalamus | association |
| LDT | Laterodorsal tegmental nucleus | Brainstem | unclassified |
| LGd | Dorsal part of the lateral geniculate complex | Thalamus | sensory |
| LGv | Ventral part of the lateral geniculate complex | Thalamus | sensory |
| LH | Lateral habenula | Epithalamus | unclassified |
| LHA | Lateral hypothalamic area | Hypothalamus | unclassified |
| LIN | Linear nucleus of the medulla | Brainstem | unclassified |
| LING | Lingula (I) | Cerebellum | unclassified |
| LP | Lateral posterior nucleus of the thalamus | Thalamus | sensory |
| LPO | Lateral preoptic area | Hypothalamus | unclassified |
| LRN | Lateral reticular nucleus | Brainstem | unclassified |
| LSc | Lateral septal nucleus, caudal (caudodorsal) part | Basal forebrain | unclassified |
| LSr | Lateral septal nucleus, rostral (rostroventral) part | Basal forebrain | unclassified |
| LSv | Lateral septal nucleus, ventral part | Basal forebrain | unclassified |
| MA | Magnocellular nucleus | Basal forebrain | unclassified |
| MARN | Magnocellular reticular nucleus | Brainstem | unclassified |
| MD | Mediodorsal nucleus of thalamus | Thalamus | association |
| MDRN | Medullary reticular nucleus | Brainstem | unclassified |
| MEA | Medial amygdalar nucleus | Amygdalar areas | association |
| MG | Medial geniculate complex | Thalamus | sensory |
| MH | Medial habenula | Epithalamus | unclassified |
| MM | Medial mammillary nucleus | Hypothalamus | unclassified |
| MOB | Main olfactory bulb | Paleocortex | sensory |
| MOp | Primary motor area | Neocortex | motor |
| MOs | Secondary motor area | Neocortex | motor |
| MPN | Medial preoptic nucleus | Hypothalamus | unclassified |
| MPO | Medial preoptic area | Hypothalamus | unclassified |
| MPT | Medial pretectal area | Midbrain | unclassified |
| MRN | Midbrain reticular nucleus | Midbrain | unclassified |
| MS | Medial septal nucleus | Basal forebrain | unclassified |
| MT | Medial terminal nucleus of the accessory optic tract | Midbrain | unclassified |
| MV | Medial vestibular nucleus | Brainstem | unclassified |
| NB | Nucleus of the brachium of the inferior colliculus | Midbrain | unclassified |
| NDB | Diagonal band nucleus | Basal forebrain | unclassified |
| NI | Nucleus incertus | Brainstem | unclassified |
| NLL | Nucleus of the lateral lemniscus | Brainstem | unclassified |
| NOD | Nodulus (X) | Cerebellum | unclassified |
| NOT | Nucleus of the optic tract | Midbrain | unclassified |
| NPC | Nucleus of the posterior commissure | Midbrain | unclassified |
| NTS | Nucleus of the solitary tract | Brainstem | unclassified |
| OP | Olivary pretectal nucleus | Midbrain | unclassified |
| ORBl | Orbital area, lateral part | Neocortex | association |
| ORBm | Orbital area, medial part | Neocortex | association |
| ORBvl | Orbital area, ventrolateral part | Neocortex | association |
| OT | Olfactory tubercle | Basal ganglia | unclassified |
| P5 | Peritrigeminal zone | Brainstem | unclassified |
| PA | Posterior amygdalar nucleus | Amygdalar areas | association |
| PAA | Piriform-amygdalar area | Amygdalar areas | association |
| PAG | Periaqueductal gray | Midbrain | unclassified |
| PAR | Parasubiculum | Periallocortex | association |
| PARN | Parvicellular reticular nucleus | Brainstem | unclassified |
| PAS | Parasolitary nucleus | Brainstem | unclassified |
| PB | Parabrachial nucleus | Brainstem | unclassified |
| PBG | Parabigeminal nucleus | Midbrain | unclassified |
| PC5 | Parvicellular motor 5 nucleus | Brainstem | unclassified |
| PCG | Pontine central gray | Brainstem | unclassified |
| PCN | Paracentral nucleus | Thalamus | association |
| PDTg | Posterodorsal tegmental nucleus | Brainstem | unclassified |
| PERI | Perirhinal area | Periallocortex | association |
| PF | Parafascicular nucleus | Thalamus | association |
| PFL | Paraflocculus | Cerebellum | unclassified |
| PG | Pontine gray | Brainstem | unclassified |
| PGRN | Paragigantocellular reticular nucleus | Brainstem | unclassified |
| PH | Posterior hypothalamic nucleus | Hypothalamus | unclassified |
| PIL | Posterior intralaminar thalamic nucleus | Thalamus | association |
| PIR | Piriform area | Paleocortex | sensory |
| PL | Prelimbic area | Neocortex | association |
| PMd | Dorsal premammillary nucleus | Hypothalamus | unclassified |
| PO | Posterior complex of the thalamus | Thalamus | sensory |
| POL | Posterior limiting nucleus of the thalamus | Thalamus | association |
| POST | Postsubiculum | Periallocortex | association |
| PP | Peripeduncular nucleus | Thalamus | unclassified |
| PPN | Pedunculopontine nucleus | Midbrain | unclassified |
| PPT | Posterior pretectal nucleus | Midbrain | unclassified |
| PR | Perireunensis nucleus | Thalamus | association |
| PRE | Presubiculum | Periallocortex | association |
| PRM | Paramedian lobule | Cerebellum | unclassified |
| PRNc | Pontine reticular nucleus, caudal part | Brainstem | unclassified |
| PRNr | Pontine reticular nucleus | Brainstem | unclassified |
| PRP | Nucleus prepositus | Brainstem | unclassified |
| PS | Parastrial nucleus | Hypothalamus | unclassified |
| PSTN | Parasubthalamic nucleus | Hypothalamus | unclassified |
| PSV | Principal sensory nucleus of the trigeminal | Brainstem | unclassified |
| PT | Parataenial nucleus | Thalamus | association |
| PVH | Paraventricular hypothalamic nucleus | Hypothalamus | unclassified |
| PVHd | Paraventricular hypothalamic nucleus, descending division | Hypothalamus | unclassified |
| PVT | Paraventricular nucleus of the thalamus | Thalamus | association |
| PYR | Pyramus (VIII) | Cerebellum | unclassified |
| Pa4 | Paratrochlear nucleus | Midbrain | unclassified |
| Pa5 | Paratrigeminal nucleus | Brainstem | unclassified |
| PeF | Perifornical nucleus | Hypothalamus | unclassified |
| PoT | Posterior triangular thalamic nucleus | Thalamus | association |
| ProS | Prosubiculum | Periallocortex | association |
| RE | Nucleus of reuniens | Thalamus | association |
| RH | Rhomboid nucleus | Thalamus | association |
| RM | Nucleus raphe magnus | Brainstem | unclassified |
| RN | Red nucleus | Midbrain | unclassified |
| RO | Nucleus raphe obscurus | Brainstem | unclassified |
| RPF | Retroparafascicular nucleus | Midbrain | unclassified |
| RR | Midbrain reticular nucleus, retrorubral area | Midbrain | unclassified |
| RSPagl | Retrosplenial area, lateral agranular part | Proisocortex | association |
| RSPd | Retrosplenial area, dorsal part | Proisocortex | association |
| RSPv | Retrosplenial area, ventral part | Periallocortex | association |
| RT | Reticular nucleus of the thalamus | Thalamus | unclassified |
| SAG | Nucleus sagulum | Midbrain | unclassified |
| SCm | Superior colliculus, motor related | Midbrain | unclassified |
| SCs | Superior colliculus, sensory related | Midbrain | unclassified |
| SF | Septofimbrial nucleus | Basal forebrain | unclassified |
| SGN | Suprageniculate nucleus | Thalamus | association |
| SH | Septohippocampal nucleus | Basal forebrain | unclassified |
| SI | Substantia innominata | Basal forebrain | unclassified |
| SIM | Simple lobule | Cerebellum | unclassified |
| SMT | Submedial nucleus of the thalamus | Thalamus | association |
| SNc | Substantia nigra, compact part | Midbrain | unclassified |
| SNr | Substantia nigra, reticular part | Midbrain | unclassified |
| SOC | Superior olivary complex | Brainstem | unclassified |
| SPA | Subparafascicular area | Thalamus | association |
| SPF | Subparafascicular nucleus | Thalamus | association |
| SPIV | Spinal vestibular nucleus | Brainstem | unclassified |
| SPVC | Spinal nucleus of the trigeminal, caudal part | Brainstem | unclassified |
| SPVI | Spinal nucleus of the trigeminal, interpolar part | Brainstem | unclassified |
| SPVO | Spinal nucleus of the trigeminal, oral part | Brainstem | unclassified |
| SSp-bfd | Primary somatosensory area, barrel field | Neocortex | sensory |
| SSp-ll | Primary somatosensory area, lower limb | Neocortex | sensory |
| SSp-m | Primary somatosensory area, mouth | Neocortex | sensory |
| SSp-n | Primary somatosensory area, nose | Neocortex | sensory |
| SSp-tr | Primary somatosensory area, trunk | Neocortex | sensory |
| SSp-ul | Primary somatosensory area, upper limb | Neocortex | sensory |
| SSp-un | Primary somatosensory area, unassigned | Neocortex | sensory |
| SSs | Supplemental somatosensory area | Neocortex | sensory |
| STN | Subthalamic nucleus | Subthalamus | unclassified |
| SUB | Subiculum | Periallocortex | association |
| SUM | Supramammillary nucleus | Hypothalamus | unclassified |
| SUT | Supratrigeminal nucleus | Brainstem | unclassified |
| SUV | Superior vestibular nucleus | Brainstem | unclassified |
| SubG | Subgeniculate nucleus | Thalamus | association |
| TEa | Temporal association areas | Neocortex | association |
| TR | Postpiriform transition area | Paleocortex | sensory |
| TRN | Tegmental reticular nucleus | Brainstem | unclassified |
| TRS | Triangular nucleus of septum | Basal forebrain | unclassified |
| TTd | Taenia tecta, dorsal part | Paleocortex | sensory |
| TTv | Taenia tecta, ventral part | Paleocortex | sensory |
| TU | Tuberal nucleus | Hypothalamus | unclassified |
| UVU | Uvula (IX) | Cerebellum | unclassified |
| V | Motor nucleus of trigeminal | Brainstem | unclassified |
| VAL | Ventral anterior-lateral complex of the thalamus | Thalamus | motor |
| VCO | Ventral cochlear nucleus | Brainstem | unclassified |
| VII | Facial motor nucleus | Brainstem | unclassified |
| VISC | Visceral area | Neocortex | sensory |
| VISa | Anterior area | Neocortex | association |
| VISal | Anterolateral visual area | Neocortex | sensory |
| VISam | Anteromedial visual area | Neocortex | sensory |
| VISl | Lateral visual area | Neocortex | sensory |
| VISli | Laterointermediate area | Neocortex | sensory |
| VISp | Primary visual area | Neocortex | sensory |
| VISpl | Posterolateral visual area | Neocortex | sensory |
| VISpm | posteromedial visual area | Neocortex | sensory |
| VISpor | Postrhinal area | Neocortex | sensory |
| VISrl | Rostrolateral visual area | Neocortex | association |
| VLPO | Ventrolateral preoptic nucleus | Hypothalamus | unclassified |
| VM | Ventral medial nucleus of the thalamus | Thalamus | motor |
| VMH | Ventromedial hypothalamic nucleus | Hypothalamus | unclassified |
| VPL | Ventral posterolateral nucleus of the thalamus | Thalamus | sensory |
| VPLpc | Ventral posterolateral nucleus of the thalamus, parvicellular part | Thalamus | sensory |
| VPM | Ventral posteromedial nucleus of the thalamus | Thalamus | sensory |
| VPMpc | Ventral posteromedial nucleus of the thalamus, parvicellular part | Thalamus | sensory |
| VTA | Ventral tegmental area | Midbrain | unclassified |
| VTN | Ventral tegmental nucleus | Midbrain | unclassified |
| VeCB | Vestibulocerebellar nucleus | Cerebellum | unclassified |
| XII | Hypoglossal nucleus | Brainstem | unclassified |
| Xi | Xiphoid thalamic nucleus | Thalamus | association |
| ZI | Zona incerta | Subthalamus | unclassified |
| root | root | Unassigned | unclassified |
| void | void | Unassigned | unclassified |
| x | Nucleus x | Brainstem | unclassified |
| y | Nucleus y | Brainstem | unclassified |

**Table S2.**
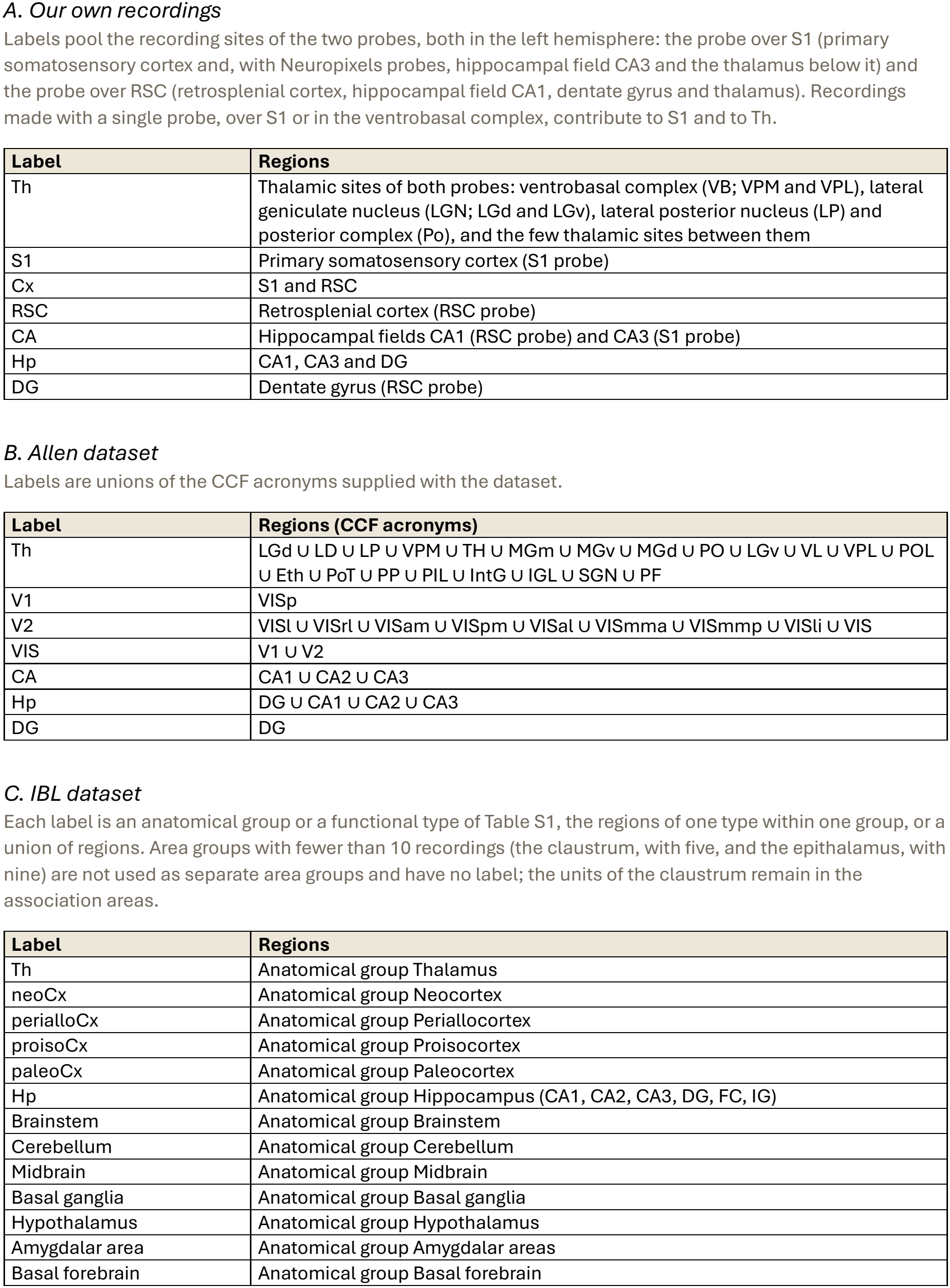
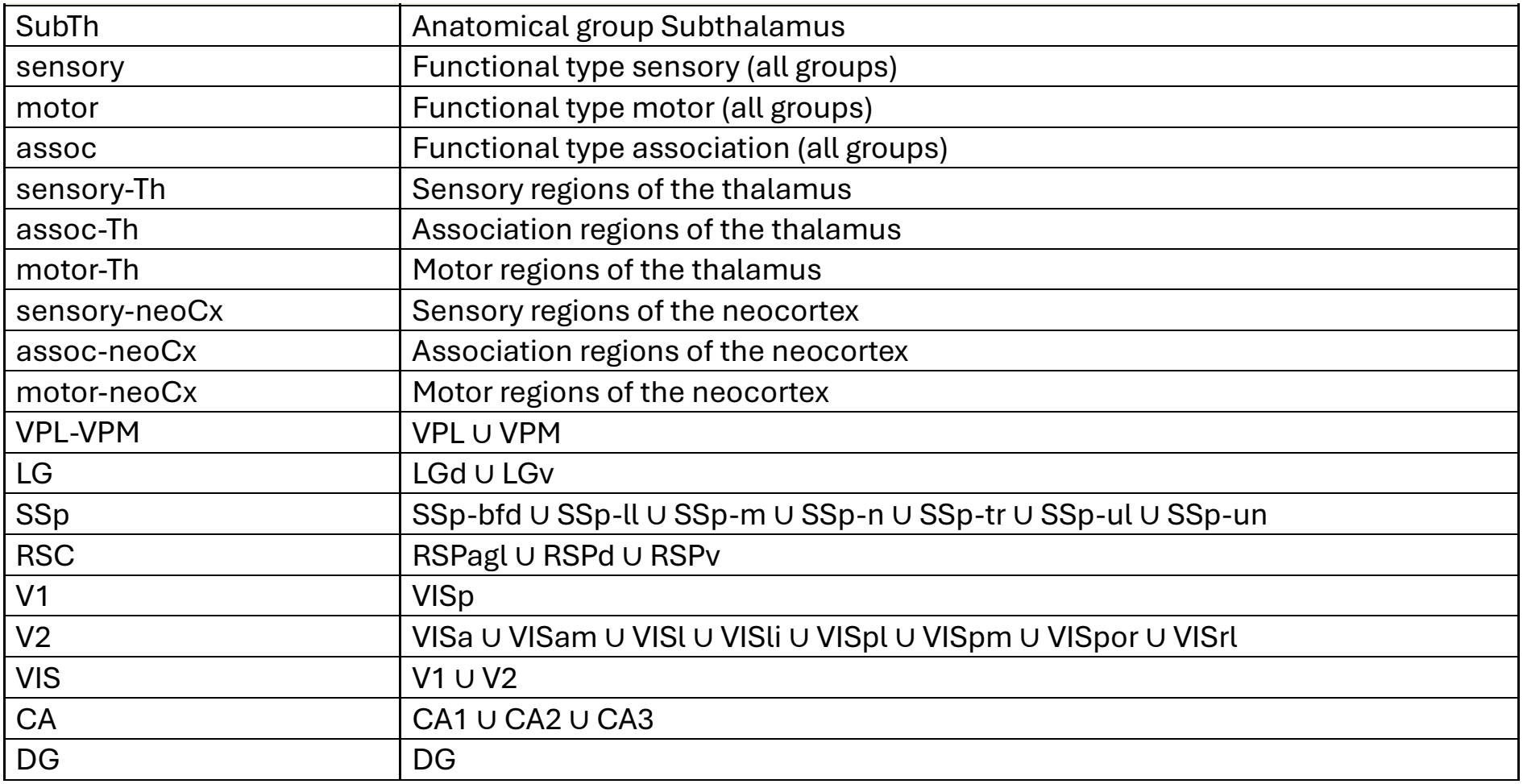
Area labels used in the text, tables and figures, defined for each dataset. The three datasets were annotated under different anatomical schemes, so the same short label (for example Th, CA or Hp) stands for a different set of regions in each of them. On the axes of Figure 2 a trailing “+” marks the positive fraction and is not part of the label; in Figure 4G the suffixes UoL and Allen mark areas of our own recordings and of the Allen dataset.

**Table S3.** Area groups in the correlation between firing rate change and positive fraction (Figure 4H). The correlation of Figure 4H is computed across 29 area groups that share no units: the 19 area groups of the IBL dataset listed in Table S4, and the five areas of our own recordings and five areas of the Allen dataset listed below. For these ten areas the firing rate change is the difference between the medians of the log firing rates of the units of the area in the dilated and in the constricted state, and the positive fraction is the mean of Table 2 or Table 3.

| **Label in Figure 4G** | **Dataset and area (Tables 2 and 3)** |
|---|---|
| CA UoL | Our own recordings, CA |
| DG UoL | Our own recordings, DG |
| RSP UoL | Our own recordings, RSC |
| S1 UoL | Our own recordings, S1 |
| Th UoL | Our own recordings, thalamus |
| CA Allen | Allen dataset, CA |
| DG Allen | Allen dataset, DG |
| Th Allen | Allen dataset, thalamus |
| V1 Allen | Allen dataset, V1 |
| V2 Allen | Allen dataset, V2 |

**Table S4.** Area groups in the correlations between phase and positive fraction (Figure 7D–F). The correlations of Figure 7D–F are computed across the 19 area groups of the IBL dataset listed below, which share no units and have at least 10 recordings each: the thalamus and the neocortex enter as their sensory, motor and association parts, and the hippocampus as CA and DG. The same 19 groups enter Figure 4H (Table S3). The claustrum and the epithalamus, with five and nine recordings, are left out.

| **Area group** | **Regions** |
|---|---|
| perialloCx | Anatomical group Periallocortex |
| proisoCx | Anatomical group Proisocortex |
| paleoCx | Anatomical group Paleocortex |
| sensory-Th | Sensory regions of the thalamus |
| assoc-Th | Association regions of the thalamus |
| motor-Th | Motor regions of the thalamus |
| sensory-neoCx | Sensory regions of the neocortex |
| assoc-neoCx | Association regions of the neocortex |
| motor-neoCx | Motor regions of the neocortex |
| CA | CA1 ∪ CA2 ∪ CA3 |
| DG | DG |
| Amygdalar area | Anatomical group Amygdalar areas |
| Basal ganglia | Anatomical group Basal ganglia |
| Hypothalamus | Anatomical group Hypothalamus |
| Midbrain | Anatomical group Midbrain |
| Cerebellum | Anatomical group Cerebellum |
| Brainstem | Anatomical group Brainstem |
| Basal forebrain | Anatomical group Basal forebrain |
| SubTh | Anatomical group Subthalamus |

**Table S5.**
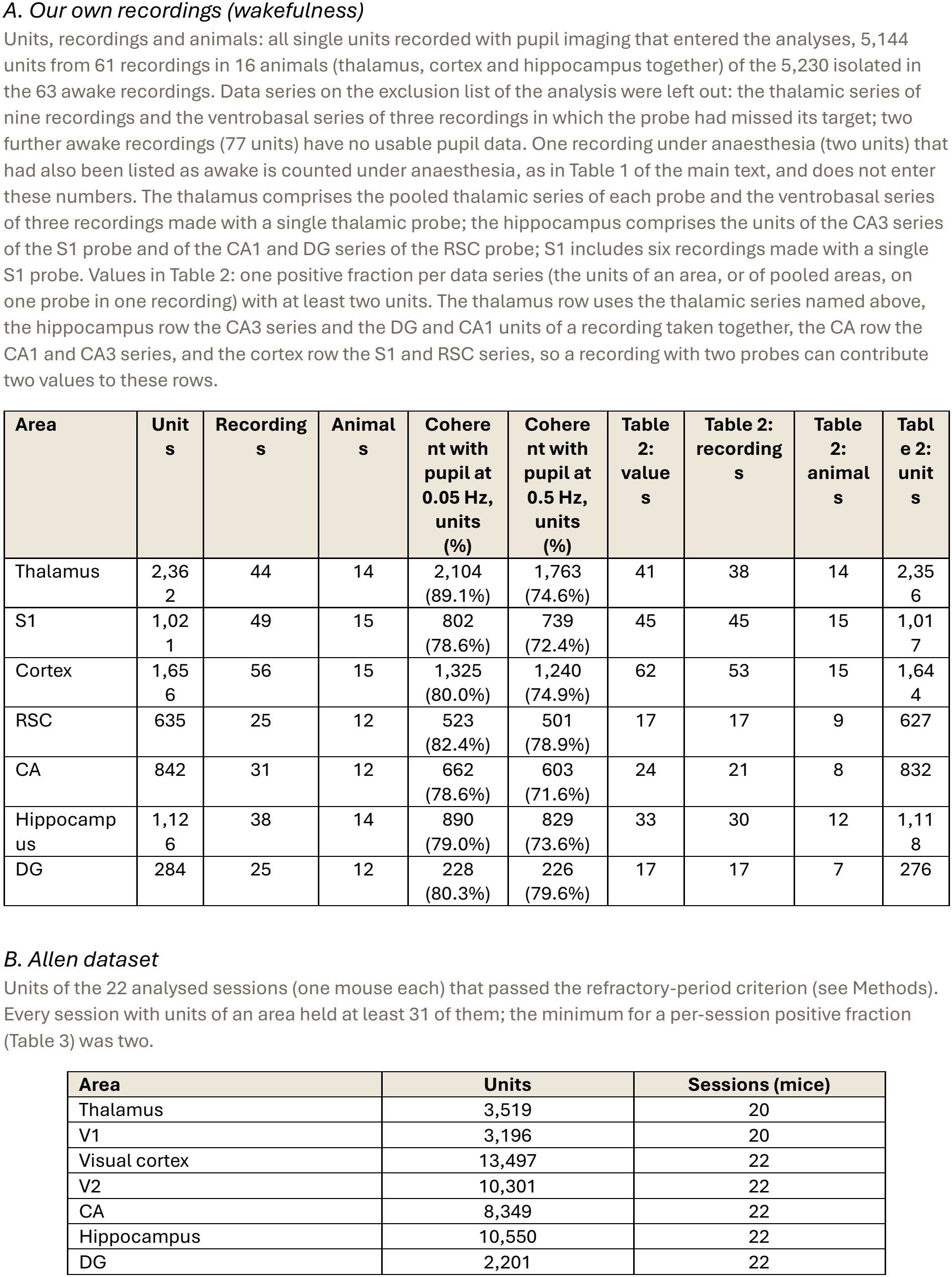
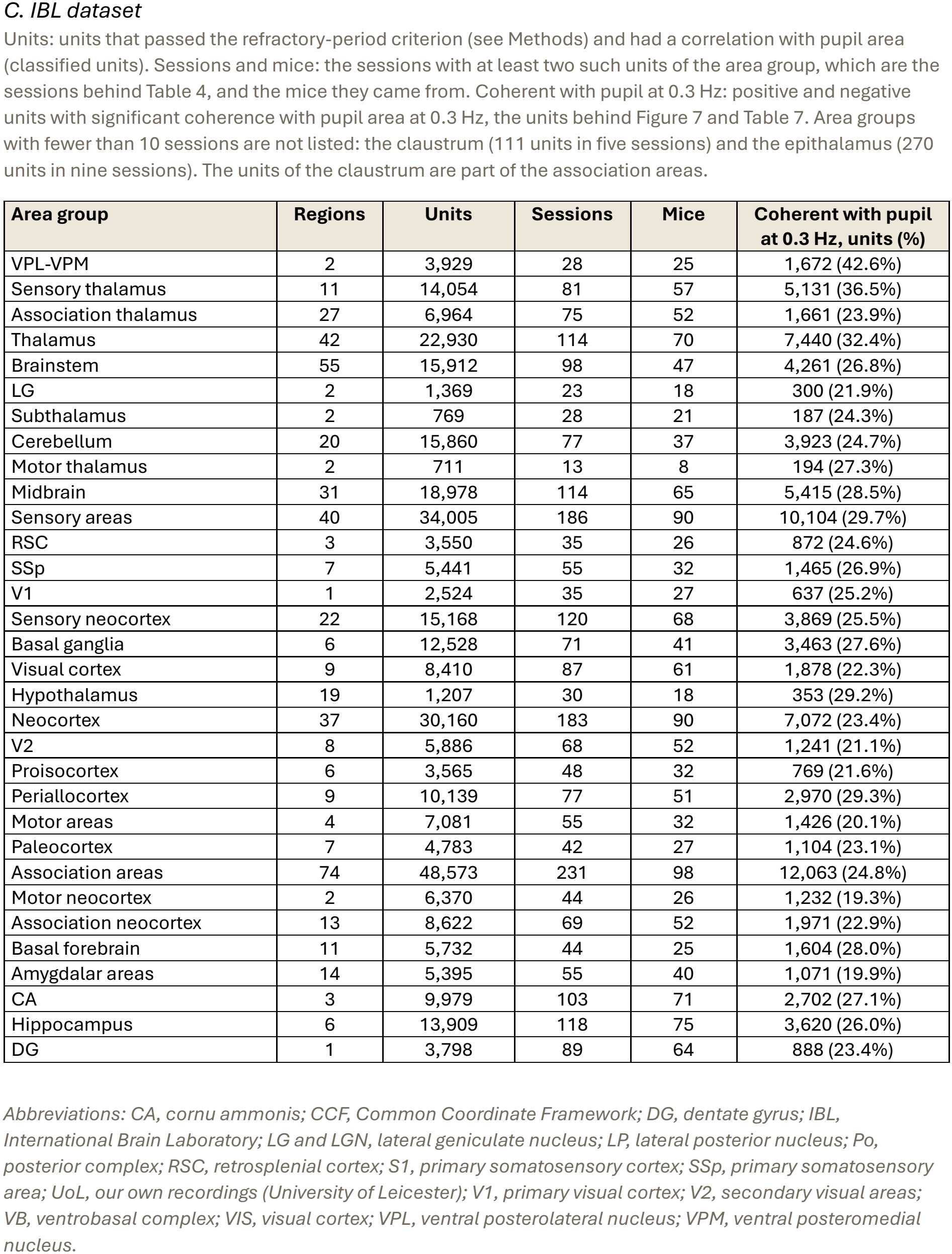
Numbers of units, recordings and animals per brain area and dataset. For every area label of Tables 2 to 4 the table gives the units, recordings and animals that entered the analyses, the values behind the per-recording positive fractions, and the units whose coherence with pupil area was significant at the frequencies analysed (Figures 3 and 7, Tables 5 and 7). A recording is one experimental session with all its probes.

| **Area** | **Units** | **Recordings** | **Animals** | **Coherent with pupil at 0.05 Hz, units (%)** | **Coherent with pupil at 0.5 Hz, units (%)** | **Table 2: values** | **Table 2: recordings** | **Table 2: animals** | **Table 2: units** |
|---|---|---|---|---|---|---|---|---|---|
| Thalamus | 2,362 | 44 | 14 | 2,104 (89.1%) | 1,763 (74.6%) | 41 | 38 | 14 | 2,356 |
| S1 | 1,021 | 49 | 15 | 802 (78.6%) | 739 (72.4%) | 45 | 45 | 15 | 1,017 |
| Cortex | 1,656 | 56 | 15 | 1,325 (80.0%) | 1,240 (74.9%) | 62 | 53 | 15 | 1,644 |
| RSC | 635 | 25 | 12 | 523 (82.4%) | 501 (78.9%) | 17 | 17 | 9 | 627 |
| CA | 842 | 31 | 12 | 662 (78.6%) | 603 (71.6%) | 24 | 21 | 8 | 832 |
| Hippocampus | 1,126 | 38 | 14 | 890 (79.0%) | 829 (73.6%) | 33 | 30 | 12 | 1,118 |
| DG | 284 | 25 | 12 | 228 (80.3%) | 226 (79.6%) | 17 | 17 | 7 | 276 |
| **Area** | **Units** | **Sessions (mice)** |  |  |  |  |  |  |  |
| Thalamus | 3,519 | 20 |  |  |  |  |  |  |  |
| V1 | 3,196 | 20 |  |  |  |  |  |  |  |
| Visual cortex | 13,497 | 22 |  |  |  |  |  |  |  |
| V2 | 10,301 | 22 |  |  |  |  |  |  |  |
| CA | 8,349 | 22 |  |  |  |  |  |  |  |
| Hippocampus | 10,550 | 22 |  |  |  |  |  |  |  |
| DG | 2,201 | 22 |  |  |  |  |  |  |  |
| **Area group** | **Regions** | **Units** | **Sessions** | **Mice** | **Coherent with pupil at 0.3 Hz, units (%)** |  |  |  |  |
| VPL-VPM | 2 | 3,929 | 28 | 25 | 1,672 (42.6%) |  |  |  |  |
| Sensory thalamus | 11 | 14,054 | 81 | 57 | 5,131 (36.5%) |  |  |  |  |
| Association thalamus | 27 | 6,964 | 75 | 52 | 1,661 (23.9%) |  |  |  |  |
| Thalamus | 42 | 22,930 | 114 | 70 | 7,440 (32.4%) |  |  |  |  |
| Brainstem | 55 | 15,912 | 98 | 47 | 4,261 (26.8%) |  |  |  |  |
| LG | 2 | 1,369 | 23 | 18 | 300 (21.9%) |  |  |  |  |
| Subthalamus | 2 | 769 | 28 | 21 | 187 (24.3%) |  |  |  |  |
| Cerebellum | 20 | 15,860 | 77 | 37 | 3,923 (24.7%) |  |  |  |  |
| Motor thalamus | 2 | 711 | 13 | 8 | 194 (27.3%) |  |  |  |  |
| Midbrain | 31 | 18,978 | 114 | 65 | 5,415 (28.5%) |  |  |  |  |
| Sensory areas | 40 | 34,005 | 186 | 90 | 10,104 (29.7%) |  |  |  |  |
| RSC | 3 | 3,550 | 35 | 26 | 872 (24.6%) |  |  |  |  |
| SSp | 7 | 5,441 | 55 | 32 | 1,465 (26.9%) |  |  |  |  |
| V1 | 1 | 2,524 | 35 | 27 | 637 (25.2%) |  |  |  |  |
| Sensory neocortex | 22 | 15,168 | 120 | 68 | 3,869 (25.5%) |  |  |  |  |
| Basal ganglia | 6 | 12,528 | 71 | 41 | 3,463 (27.6%) |  |  |  |  |
| Visual cortex | 9 | 8,410 | 87 | 61 | 1,878 (22.3%) |  |  |  |  |
| Hypothalamus | 19 | 1,207 | 30 | 18 | 353 (29.2%) |  |  |  |  |
| Neocortex | 37 | 30,160 | 183 | 90 | 7,072 (23.4%) |  |  |  |  |
| V2 | 8 | 5,886 | 68 | 52 | 1,241 (21.1%) |  |  |  |  |
| Proisocortex | 6 | 3,565 | 48 | 32 | 769 (21.6%) |  |  |  |  |
| Periallocortex | 9 | 10,139 | 77 | 51 | 2,970 (29.3%) |  |  |  |  |
| Motor areas | 4 | 7,081 | 55 | 32 | 1,426 (20.1%) |  |  |  |  |
| Paleocortex | 7 | 4,783 | 42 | 27 | 1,104 (23.1%) |  |  |  |  |
| Association areas | 74 | 48,573 | 231 | 98 | 12,063 (24.8%) |  |  |  |  |
| Motor neocortex | 2 | 6,370 | 44 | 26 | 1,232 (19.3%) |  |  |  |  |
| Association neocortex | 13 | 8,622 | 69 | 52 | 1,971 (22.9%) |  |  |  |  |
| Basal forebrain | 11 | 5,732 | 44 | 25 | 1,604 (28.0%) |  |  |  |  |
| Amygdalar areas | 14 | 5,395 | 55 | 40 | 1,071 (19.9%) |  |  |  |  |
| CA | 3 | 9,979 | 103 | 71 | 2,702 (27.1%) |  |  |  |  |
| Hippocampus | 6 | 13,909 | 118 | 75 | 3,620 (26.0%) |  |  |  |  |
| DG | 1 | 3,798 | 89 | 64 | 888 (23.4%) |  |  |  |  |

*Abbreviations: CA, cornu ammonis; CCF, Common Coordinate Framework; DG, dentate gyrus; IBL, International Brain Laboratory; LG and LGN, lateral geniculate nucleus; LP, lateral posterior nucleus; Po, posterior complex; RSC, retrosplenial cortex; S1, primary somatosensory cortex; SSp, primary somatosensory area; UoL, our own recordings (University of Leicester); V1, primary visual cortex; V2, secondary visual areas; VB, ventrobasal complex; VIS, visual cortex; VPL, ventral posterolateral nucleus; VPM, ventral posteromedial nucleus.*

